# How Cell-State Composition Reshapes Transcription Factor Rankings and Inferred Reachability in Kidney and Lung Epithelia

**DOI:** 10.64898/2026.12.29.777335

**Authors:** Fatemeh Nazari, Vahid Anari, Zahra Jafarisavari

**Affiliations:** School of Medicine, Tehran Medical Sciences, Islamic Azad University, Tehran, Iran; Pediatric Urology and Regenerative Medicine Research Center, Gene, Cell & Tissue Research Institute, Tehran University of Medical Sciences, Tehran, Iran; RECETOX, Faculty of Science, Masaryk University, Brno, Czech Republic

**Keywords:** single-cell transcriptomics, cell-state composition, transcription factor prioritization, linear reachability, covariance decomposition, epithelial repair

## Abstract

Single-cell studies of epithelial repair routinely infer regulatory associations from mixed healthy and injured cells. We tested how cell-state proportions reshape linear reachability and transcription factor (TF) rankings across 280,893 epithelial profiles from six kidney and lung cohorts (216 human donors, two murine datasets) plus five human bulk TF perturbations. Linking the law of total covariance to a rank-one Sherman–Morrison gain decomposition, finite-sample (*N* = 1,000) pooled capacity curves closely tracked the exact mixture-covariance identity in mouse discovery, KPMP, and Wilson kidney cohorts (*R*^2^ = 0.92–0.9625; flattening near unity in Kuppe CD10^+^ scRNA-seq where transferred separation was absent) and human lung (*R*^2^ = 0.991–0.995). Across held-out KPMP donors, training moments preserved curve shape (*r* = 0.84–0.91, rising to 0.94–0.98 excluding *p* = 1 in a separate leakage-free replication), whereas negative ratio *R*^2^ was dominated by unseen-donor local denominator error (78.5%–81.3% of combined numerator–denominator log-MSE). Pooling reordered top TFs and induced fitted gain sign reversals, persisting under non-TF PCA and Vanderbilt-only lung refitting. In a 40-setting donor-disjoint KPMP benchmark conditional on the fixed 799-gene representation, focal-only estimation improved top-3 overlap at *n*_*I*_ = 500 (8/8 settings), whereas pooling preserved higher full-18-TF Spearman correlation (40/40), showing that the preferred estimator depends on the targeted ranking objective.

## 1 Introduction

Acute kidney injury (AKI) is common among hospitalized patients and frequently initiates or accelerates progression to chronic kidney disease (CKD) [1, 2]. Single-nucleus, single-cell, and spatial transcriptomic atlases of human and murine kidneys have defined injury-associated proximal tubule (PT) states—variously annotated as failed-repair PT (frPT), *NewPT2*, PT_VCAM1_, or adaptive/maladaptive aPT—residing within fibroinflammatory microenvironments linked to clinical decline [3, 4, 5, 6, 7, 8, 9, 10, 11, 12]. As highlighted in recent syntheses of failed tubule repair [12], a central open question is whether persistent failed-repair cells can be therapeutically coerced back into differentiated epithelium, and how to distinguish transcriptional markers of the injured state from true regulatory drivers using cross-sectional single-cell snapshots. Compared with differentiated solute-transporting PT epithelium (*HNF4A, PPARA, ESRRG, SLC34A1, LRP2*), persistent injury states upregulate *VCAM1, HAVCR1*, and NF-*κ*B/AP-1/SOX-associated programs (*SOX9, SOX4, NFKB1, NFAT5, CREB5, KLF6, GLIS3*) [4, 13, 9, 14, 12].

Recent computational studies have used regularized regression, gene regulatory network inference, and deep perturbation models to nominate candidate transcription factors (TFs) and predict cellular responses to genetic interventions [15, 16, 14, 17]. In parallel, mathematical frameworks grounded in network controllability, linear reprogramming theory, RNA velocity, dynamical vector fields, and Optimal Transport (OT) have been developed to infer trajectories and evaluate whether damaged cellular states can be steered back toward healthy attractors [18, 19, 20, 21, 22, 23, 24, 25]. Yet inferring cellular reachability, candidate TF priorities, and model-inferred early- versus late-stage capacity from observational single-cell atlases encounters three coupled methodological hurdles.

First, cross-species integration methods such as Harmony [26] or target-cohort *z*-scoring borrow population statistics from the target dataset, preventing single-sample inference when a new biopsy arrives alone, while donor-level transcriptional summaries can conflate injured-cell abundance with intrinsic within-state transcriptional severity and may fail to transfer across sequencing modalities or FACS gating strategies. Second, fitting TF-expression-associated state operators across pooled healthy and injured tissue mixes within-state regulation with between-state covariance, potentially distorting not only inferred reachability magnitudes but also the identity and fitted gain sign of prioritized TFs as the injured-cell fraction *p* varies across cohorts—an effect we evaluate here in both kidney and lung epithelia (noting that mixtures can leave top ranks unchanged when conditional gains are identical). Third, recent perturbation benchmarks demonstrate that complex nonlinear architectures rarely outperform calibrated linear baselines once shared perturbation mean-shifts are controlled [27, 28], and that crossing a linear classifier boundary in an ambient embedding does not by itself guarantee geometric proximity to the healthy cellular distribution [29, 30, 31].

Here, we center our study on a single methodological question: how does epithelial cell-state composition reshape the transcription factors prioritized by observational linear models and their inferred directional reachability? Rather than introducing the law of total covariance itself—which is classical—our contribution links pure-state mixture moments via a rank-one Sherman–Morrison gain decomposition directly to TF rank reordering, fitted gain sign reversals, and finite-sample, sample-size-dependent trade-offs between pooled and state-stratified regression. Building on regularized regression approaches such as Ledru et al. [14], we evaluate this framework across 280,893 epithelial profiles from six kidney and lung cohorts (216 human donors and two murine datasets), supported by cross-species classification audits, five human single-TF perturbation contrasts, and a supplementary Optimal Transport temporal analysis (Electronic Supplementary Material, Note S1).

## 2 Results

### 2.1 Auditing the cross-species injury axis *w* across murine and human kidney cohorts

To enable single-sample scoring without recomputing target-cohort statistics at inference, we intersected murine longitudinal IRI snRNA-seq nuclei (GSE139107 [4]; 50,175 PT nuclei across six timepoints) and human Kidney Precision Medicine Project (KPMP) snRNA-seq biopsies [10] (87,599 PT nuclei across 79 donors) on 799 shared gene symbols, retaining 18 conserved candidate TFs. Each 799-gene log-expression profile *x*_*i*_ ∈ ℝ^799^ underwent row-wise *L*_2_ normalization 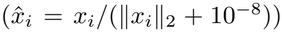, was centered using the frozen murine reference mean *µ*_ref_ ∈ ℝ^799^, and was projected onto the top *d* = 30 principal components *V*_30_ ∈ ℝ^799*×*30^ fitted exclusively on GSE139107, yielding the cell state vector 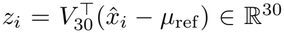 (Figure 1A). A balanced *L*_2_-regularized logistic classifier trained on murine Healthy Control (*PTS1/S2/S3*, label 0) versus *NewPT2* (label 1) defined the linear failed-repair score *ℓ*(*z*) = *w*^*⊤*^*z* + *b* (*w* ∈ ℝ^30^, *b* ∈ ℝ), with *ℓ*(*z*) *>* 0 denoting the injured half-space and *ℓ*(*z*) ≤ 0 the healthy half-space. Because upstream gene-set selection in KPMP preprocessing informed the 799-gene intersection, we refer to KPMP scoring as target-cohort-independent normalization at inference and separately evaluate mouse-only variance-ranked genes plus the fixed 18-TF panel on independent external human cohorts below, as well as a strict non-TF PCA representation removing all 18 candidate TFs from the 799-gene feature space (781 non-TF genes).

**Figure 1:**
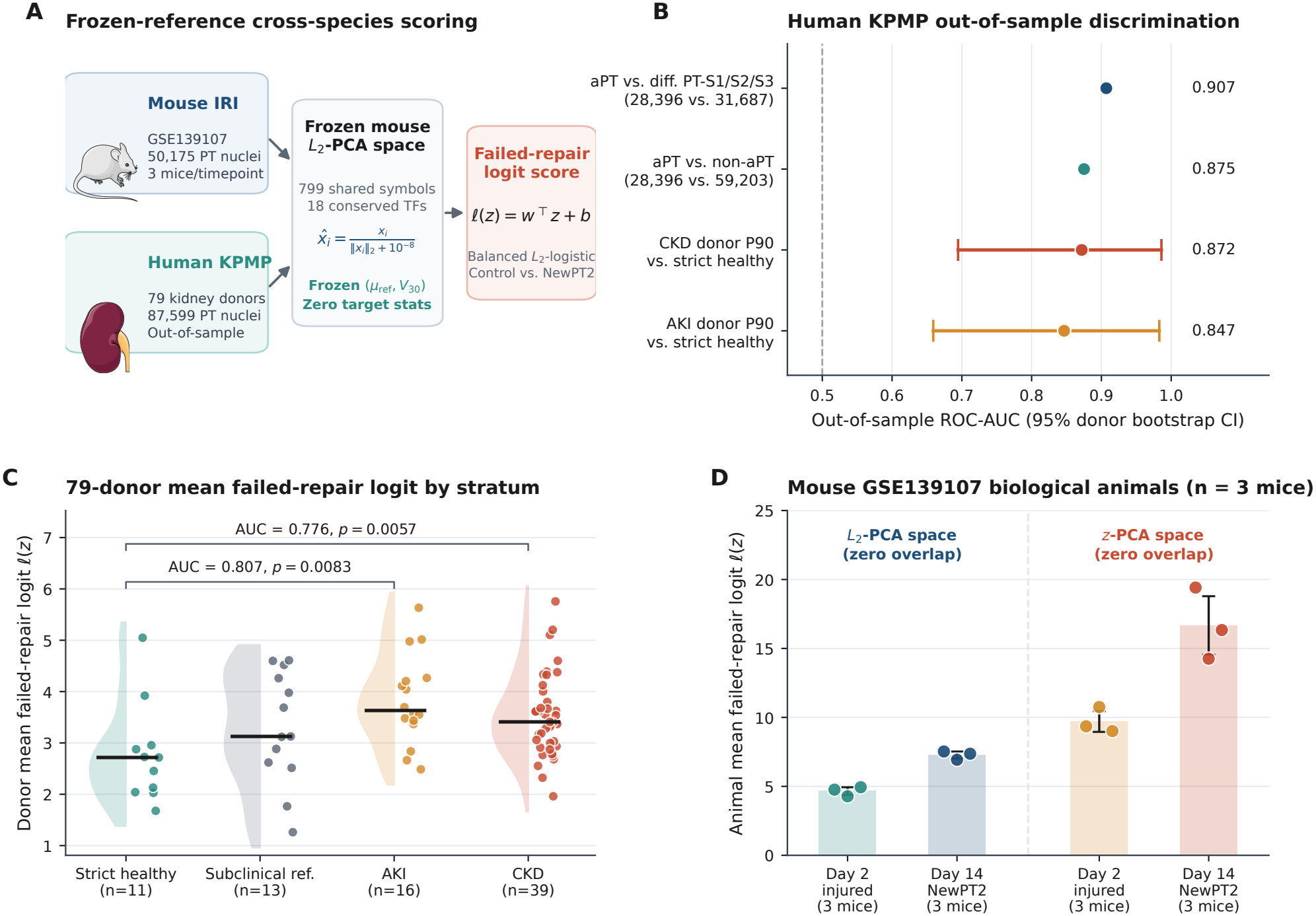
Target-Cohort-Independent Cross-Species Scoring and 79-Donor KPMP Audit. (A) Unified 799-symbol *L*_2_-PCA workflow using frozen murine parameters (*µ*_ref_, *V*_30_, *w, b*) with zero target-cohort statistics at inference. (B) Out-of-sample human KPMP ROC-AUC for aPT vs. differentiated PT-S1/S2/S3 (0.907), aPT vs. non-aPT (0.875), and donor 90th-percentile separation against Strict Healthy Reference (*n* = 11); 10,000-iteration donor bootstrap 95% CIs are shown for the two donor P90 rows (upper two rows are cell-level endpoints). (C) 79-donor mean FR logit distributions across Strict Healthy (*n* = 11), Subclinical Reference (*n* = 13), AKI (*n* = 16), and CKD (*n* = 39), with two-sided Mann-Whitney *U p* values (SciPy default) and matched ROC-AUC. (D) Biological animal-level mean FR logits in GSE139107 (*n* = 3 mice per timepoint after collapsing technical libraries `1_1/1_2` and `2_1/2_2`) comparing Day 2 injured and Day 14 *NewPT2* in *L*_2_-PCA (left) and *z*-PCA (right), showing zero overlap.

Before evaluating cross-species transfer, we benchmarked the exact 799-gene *L*_2_-PCA classifier on held-out mice inside GSE139107 using strict leave-one-biological-animal-out (LOAO) cross-validation across all 18 biological animals (10,793 Control *PTS1/S2/S3* vs. 3,816 *NewPT2* nuclei; technical libraries grouped by mouse ID, refitting *µ*_ref_, 30D *L*_2_-PCA, and logistic weights inside each fold). Across 18 biological mice, leave-one-animal-out cross-validation yielded a pooled out-of-fold cell-level ROC-AUC = 0.9972 (PR-AUC = 0.9949, balanced accuracy 0.9838; 3-fold replicate-ID CV mean ROC-AUC = 0.9971 ± 0.0022; Supplementary Table S4). Animal-by-state mean logits showed complete separation between Control *PTS1/S2/S3* (−4.72 to −3.84) and *NewPT2* (+0.85 to +7.34) aggregates. Because *NewPT2* spans all 18 biological mice—including 54 nuclei across all 3 sham Control mice (so 3 unique animals contribute to Control *PTS1/S2/S3*, 18 to *NewPT2*, and all 3 sham Control animals contribute to both states)— this aggregate-level separation is therefore interpreted strictly as a descriptive summary of cell-state discrimination rather than a one-score-per-animal diagnostic classifier. Projecting all 87,599 human KPMP PT nuclei out-of-sample onto the frozen murine representation separated author-annotated injured aPT (*n* = 28,396) from differentiated PT (*PT-S1/S2/S3* ; *n* = 31,687) with ROC-AUC = 0.907 and from all non-aPT PT nuclei (*n* = 59,203) with ROC-AUC = 0.875 (Figure 1B). Excluding all 18 candidate TFs from PCA construction (781 non-TF genes) preserved cell discrimination (ROC-AUC = 0.884 vs. differentiated PT and 0.846 vs. non-aPT).

At the patient level (*n* = 79 donors), auditing cohort metadata resolved four clinical strata: Strict Healthy Reference (*n* = 11), Subclinical Reference (*n* = 13: 6 tumor nephrectomy, 4 healthy stone donors, 3 deceased donors), AKI (*n* = 16), and CKD (*n* = 39). Upper-tail (90th-percentile) donor scores 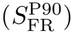 consistently separated both AKI (AUC = 0.847, *p* = 0.0028) and CKD (AUC = 0.872, *p* = 2.0 × 10^*−*4^) from Strict Healthy controls (Figure 1B; Table 1), with slightly lower discrimination for donor means (AUC = 0.807 and 0.776). Including subclinical reference biopsies in the control pool attenuated but preserved separation in nominal exploratory comparisons (AUC = 0.701–0.712, nominal *p* ≤ 0.035; complete 10,000-iteration bootstrap 95% CIs and Mann-Whitney *U* statistics in Supplementary Table S5).

**Table 1:**
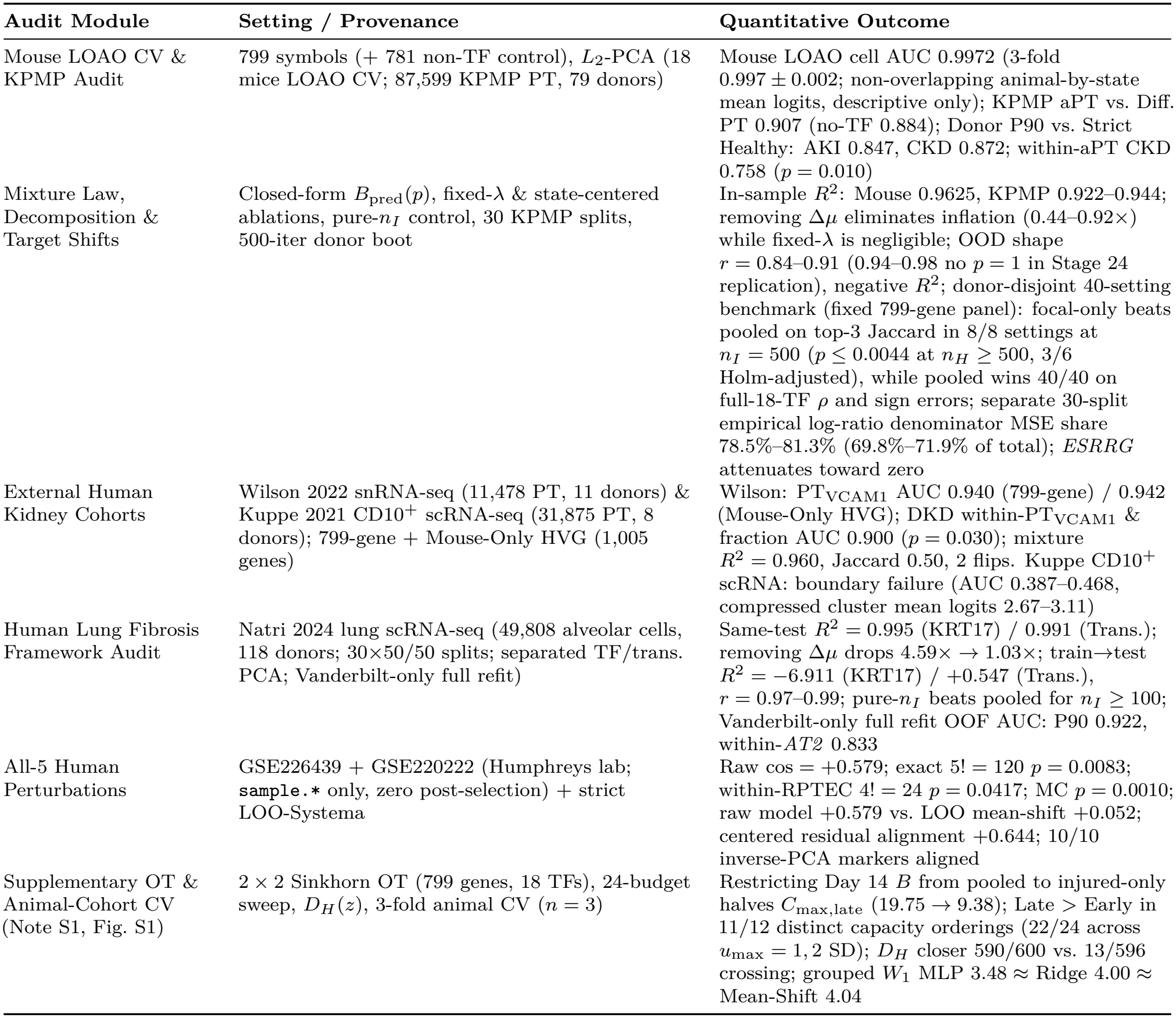
Summary of Quantitative Audit Outcomes Across Kidney and Lung Cohorts.

| **Audit Module** | **Setting / Provenance** | **Quantitative Outcome** |
|---|---|---|
| Mouse LOAO CV & KPMP Audit | 799 symbols (+ 781 non-TF control), *L*<sub>2</sub>-PCA (18 mice LOAO CV; 87,599 KPMP PT, 79 donors) | Mouse LOAO cell AUC 0.9972 (3-fold 0.997 ± 0.002; non-overlapping animal-by-state mean logits, descriptive only); KPMP aPT vs. Diff. PT 0.907 (no-TF 0.884); Donor P90 vs. Strict Healthy: AKI 0.847, CKD 0.872; within-aPT CKD 0.758 (*p* = 0.010) |
| Mixture Law, Decomposition & Target Shifts | Closed-form *B*<sub>pred</sub>(*p*), fixed-*λ* & state-centered ablations, pure-*n*<sub>*I*</sub> control, 30 KPMP splits, 500-iter donor boot | In-sample *R*<sup>2</sup>: Mouse 0.9625, KPMP 0.922–0.944; removing Δ*µ* eliminates inflation (0.44–0.92×) while fixed-*λ* is negligible; OOD shape *r* = 0.84–0.91 (0.94–0.98 no *p* = 1 in Stage 24 replication), negative *R*<sup>2</sup>; donor-disjoint 40-setting benchmark (fixed 799-gene panel): focal-only beats pooled on top-3 Jaccard in 8/8 settings at *n*<sub>*I*</sub> = 500 (*p* ≤ 0.0044 at *n*<sub>*H*</sub> ≥ 500, 3/6 Holm-adjusted), while pooled wins 40/40 on full-18-TF *ρ* and sign errors; separate 30-split empirical log-ratio denominator MSE share 78.5%–81.3% (69.8%–71.9% of total); *ESRRG* attenuates toward zero |
| External Human Kidney Cohorts | Wilson 2022 snRNA-seq (11,478 PT, 11 donors) & Kuppe 2021 CD10<sup>+</sup> scRNA-seq (31,875 PT, 8 donors); 799-gene + Mouse-Only HVG (1,005 genes) | Wilson: PT<sub>VCAM1</sub> AUC 0.940 (799-gene) / 0.942 (Mouse-Only HVG); DKD within-PT<sub>VCAM1</sub> & fraction AUC 0.900 (*p* = 0.030); mixture *R*<sup>2</sup> = 0.960, Jaccard 0.50, 2 flips. Kuppe CD10<sup>+</sup> scRNA: boundary failure (AUC 0.387–0.468, compressed cluster mean logits 2.67–3.11) |
| Human Lung Fibrosis Framework Audit | Natri 2024 lung scRNA-seq (49,808 alveolar cells, 118 donors; 30×50/50 splits; separated TF/trans. PCA; Vanderbilt-only full refit) | Same-test *R*<sup>2</sup> = 0.995 (KRT17) / 0.991 (Trans.); removing Δ*µ* drops 4.59× → 1.03×; train→test *R*<sup>2</sup> = −6.911 (KRT17) / +0.547 (Trans.), *r* = 0.97–0.99; pure-*n*<sub>*I*</sub> beats pooled for *n*<sub>*I*</sub> ≥ 100; Vanderbilt-only full refit OOF AUC: P90 0.922, within-*AT2* 0.833 |
| All-5 Human Perturbations | GSE226439 + GSE220222 (Humphreys lab; sample.* only, zero post-selection) + strict LOO-Systema | Raw cos = +0.579; exact 5! = 120 *p* = 0.0083; within-RPTEC 4! = 24 *p* = 0.0417; MC *p* = 0.0010; raw model +0.579 vs. LOO mean-shift +0.052; centered residual alignment +0.644; 10/10 inverse-PCA markers aligned |
| Supplementary OT & Animal-Cohort CV (Note S1, Fig. S1) | 2 × 2 Sinkhorn OT (799 genes, 18 TFs), 24-budget sweep, *D*<sub>*H*</sub>(*z*), 3-fold animal CV (*n* = 3) | Restricting Day 14 *B* from pooled to injured-only halves *C*<sub>max,late</sub> (19.75 → 9.38); Late > Early in 11/12 distinct capacity orderings (22/24 across *u*<sub>max</sub> = 1, 2 SD); *D*<sub>*H*</sub> closer 590/600 vs. 13/596 crossing; grouped *W*<sub>1</sub> MLP 3.48 ≈ Ridge 4.00 ≈ Mean-Shift 4.04 |

In murine GSE139107, auditing the `Replicates` metadata revealed that libraries `1_1/1_2` and `2_1/2_2` represent technical libraries grouped within three independent biological animals at each terminal sampling timepoint (Day 2 and Day 14 animals were euthanized separately in Kirita et al. [4] and are not longitudinal repeated measures of the same individuals). Aggregating to the biological animal level (*n* = 3 mice per timepoint), Day 14 *NewPT2* animal means exceeded Day 2 injured animal means with no overlap in both *L*_2_-PCA (Day 2: 4.28–4.94 vs. Day 14: 6.93–7.53) and *z*-PCA (Day 2: 9.01–10.75 vs. Day 14: 14.25–19.41; Figure 1D). In an external murine scRNA-seq cohort contrasting surgical models biased toward repair (IRI/CL-NX) versus atrophy (U-IRI; GSE197626 [13], 49,958 PT cells across 14 mice, evaluated separately on 2,747 shared symbols under cohort *z*-scoring; Supplementary Table S1), projection separated *Injured PT* from healthy PT (AUC = 0.979) and distinguished atrophy-dominant from repair-dominant groups within *Injured PT* (AUC = 0.738–0.769 across Days 7–30).

### 2.2 Mixture covariance analytically predicts reachability distortion and unseen-donor curve shape

For each cell *i* in a population of size *N*, let *Z*_*i*_ ≡ *z*_*i*_ ∈ ℝ^*d*^ (*d* = 30) denote its PCA state vector and let *X*_*i*_ ∈ ℝ^*q*^ (*q* = 18) denote its standardized expression vector across the *q* candidate TFs (distinct from the full 799-gene profile *x*_*i*_ in Section 2.1; standardized by fixed global TF standard deviations unless noted). Stacking column-centered observations as *X*_*c*_ ∈ ℝ^*N×q*^ and *Z*_*c*_ ∈ ℝ^*N×d*^ defines the empirical covariances 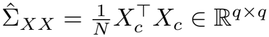 and 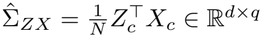, from which the linear TF-to-state operator *B* ∈ ℝ^*d×q*^ is estimated by centered Ridge regression,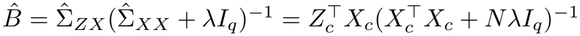, with scale-matched penalty 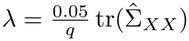 Given a fitted operator *B*, consider a hypothetical standardized TF shift *u* ∈ ℝ^*q*^ (in TF SD units) mapping *z* to *z*^*′*^ = *z* + *Bu* under *k*-sparse box bounds (∥*u*∥_0_ ≤ *k*, ∥*u*∥_*∞*_ ≤ *u*_max_ = 2.0 SD). Defining the induced TF gain vector *g* = *B*^*⊤*^*w* ∈ ℝ^*q*^ and its sorted absolute entries |*g*|_(1)_ ≥ |*g*|_(2)_ ≥ · · · ≥ |*g*|_(*q*)_, the exact maximum achievable reduction in *ℓ*(*z*) is (Proposition 1, Methods):

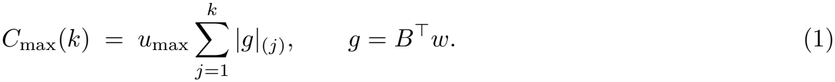

Equation (1) is strictly a mathematical property of the fitted linear operator *B* and imposed box bounds rather than a claim of biological feasibility: a cell with *ℓ*(*z*) *>* 0 can cross the linear boundary *ℓ*(*z*^*′*^) ≤ 0 under bounded *k*-sparse linear control if and only if *ℓ*(*z*) ≤ *C*_max_(*k*).

When *B* is estimated across pooled healthy and injured cells rather than within the injured subpopulation alone (*p* = 1), the normalized pooled-to-local capacity ratio *R*_*k*_(*p*) = *C*_max_(*k*; *p*)*/C*_max_(*k*; 1) (evaluated at *k* = 3 unless stated) varies sharply with the injured-cell fraction *p* ∈ (0, 1]. Let pure healthy (*H*, fraction 1 − *p*) and injured (*I*, fraction *p*) populations have moments (*µ*_*X,H*_, *µ*_*Z,H*_, Σ_*XX,H*_, Σ_*ZX,H*_) and (*µ*_*X,I*_, *µ*_*Z,I*_, Σ_*XX,I*_, Σ_*ZX,I*_) with mean shifts Δ*µ*_*X*_ = *µ*_*X,I*_ − *µ*_*X,H*_ ∈ ℝ^*q*^ and Δ*µ*_*Z*_ = *µ*_*Z,I*_ − *µ*_*Z,H*_ ∈ ℝ^*d*^. By the law of total covariance, pooling yields closed-form mixture moments (Figure 2A):

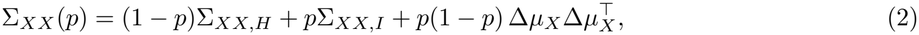

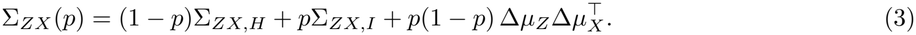

**Figure 2:**
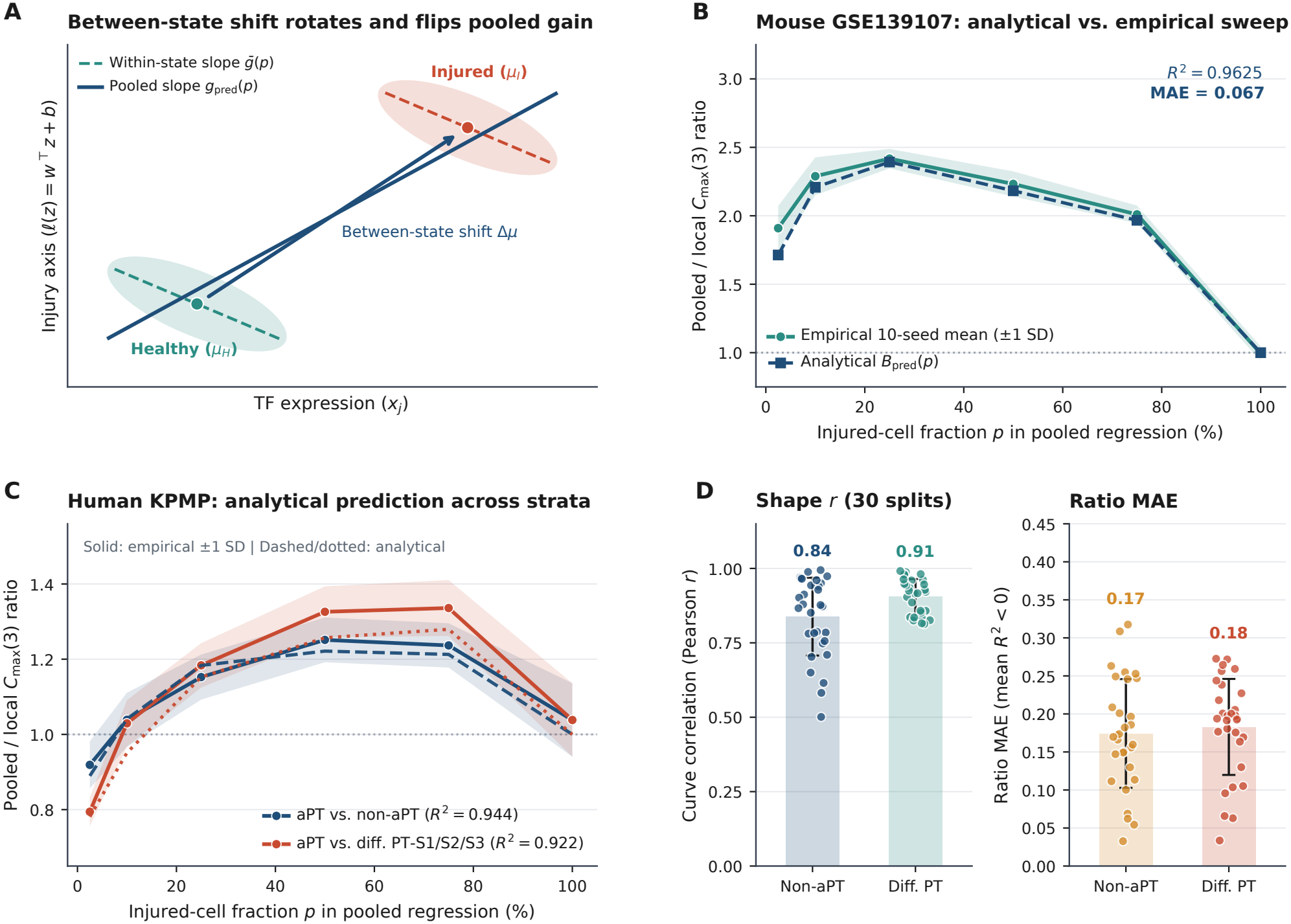
Analytical Mixture-Covariance Theory Predicts Reachability Distortion and Unseen-Donor Curve Shape. (A) Geometric schematic illustrating how the between-state shift Δ*µ* = *µ*_*I*_ *− µ*_*H*_ rotates and can invert the pooled regression slope *g*_pred_(*p*) relative to the within-state slope 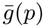(Equations 2–4). (B) Mouse GSE139107 fixed-SD sweep (*N* = 1,000, 10 seeds, shaded *±*1 SD) overlaid with closed-form analytical prediction (*R*^2^ = 0.9625, MAE = 0.067). (C) Human KPMP fixed-SD sweeps for aPT vs. non-aPT (*R*^2^ = 0.944) and aPT vs. differentiated PT-S1/S2/S3 (*R*^2^ = 0.922). (D) Out-of-donor generalization across 30 random 50/50 KPMP donor splits relative to *C*_max_(3, *p* = 1): curve shape correlates with test curves (Pearson *r* = 0.84 non-aPT, 0.91 differentiated PT; rising to 0.94 and 0.98 excluding *p* = 1 in the separate Stage 24 replication), whereas mean out-of-donor *R*^2^ for the capacity ratio is negative (*−*1.44 for non-aPT and *−*0.40 for differentiated PT).

Substituting Equations 2–3 into *B*_pred_(*p*) = Σ_*ZX*_ (*p*)[Σ_*XX*_ (*p*) + *λ*(*p*)*I*_*q*_]^*−*1^ with 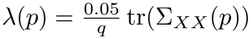 determines both the capacity ratio curve 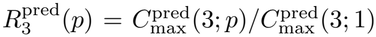 and the induced TF gain vector *g*_pred_(*p*) = *B*_pred_(*p*)^*⊤*^*w* directly from pure-population moments without resampling. Moreover, because the between-state covariance term 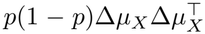 is a rank-one update to the within-state regularized covariance *A*(*p*) = (1 − *p*)Σ_*XX,H*_ + *p*Σ_*XX,I*_ + *λ*(*p*)*I*_*q*_, the Sherman–Morrison identity yields an exact closed-form decomposition of the pooled gain vector (Proposition 2, Methods):

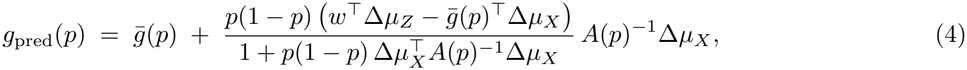

where 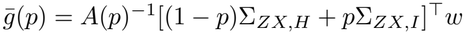 is the exact state-centered (within-state) gain vector retaining the mixture-dependent ridge scale *λ*(*p*) inside *A*(*p*) (distinct from the fixed-*λ*_ref_ ablation evaluated below). Equation (4) shows explicitly why the distortion peak need not occur at *p* = 0.50 (as *A*(*p*)^*−*1^ and 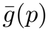 vary asymmetrically with *p*), why zeroing Δ*µ* collapses capacity inflation under observed positive-alignment conditions, and the exact condition for a rank-one-induced reversal relative to the within-state gain 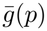 coordinate *j* flips sign relative to 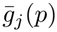 whenever the rank-one correction *δ*_*j*_(*p*) along [*A*(*p*)^*−*1^Δ*µ*_*X*_]_*j*_ opposes 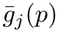 and exceeds 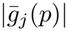. Total sign reversals relative to the local injured-state gain (*g*_*j*_(*p*) *g*_*j*_(1) *<* 0, counted in Figure 3B) can therefore arise either from within-state covariance mixing 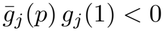, even when Δ*µ* = 0) or specifically from the rank-one between-state correction *δ*_*j*_(*p*) (decomposed separately below and in Supplementary Table S6).

**Figure 3:**
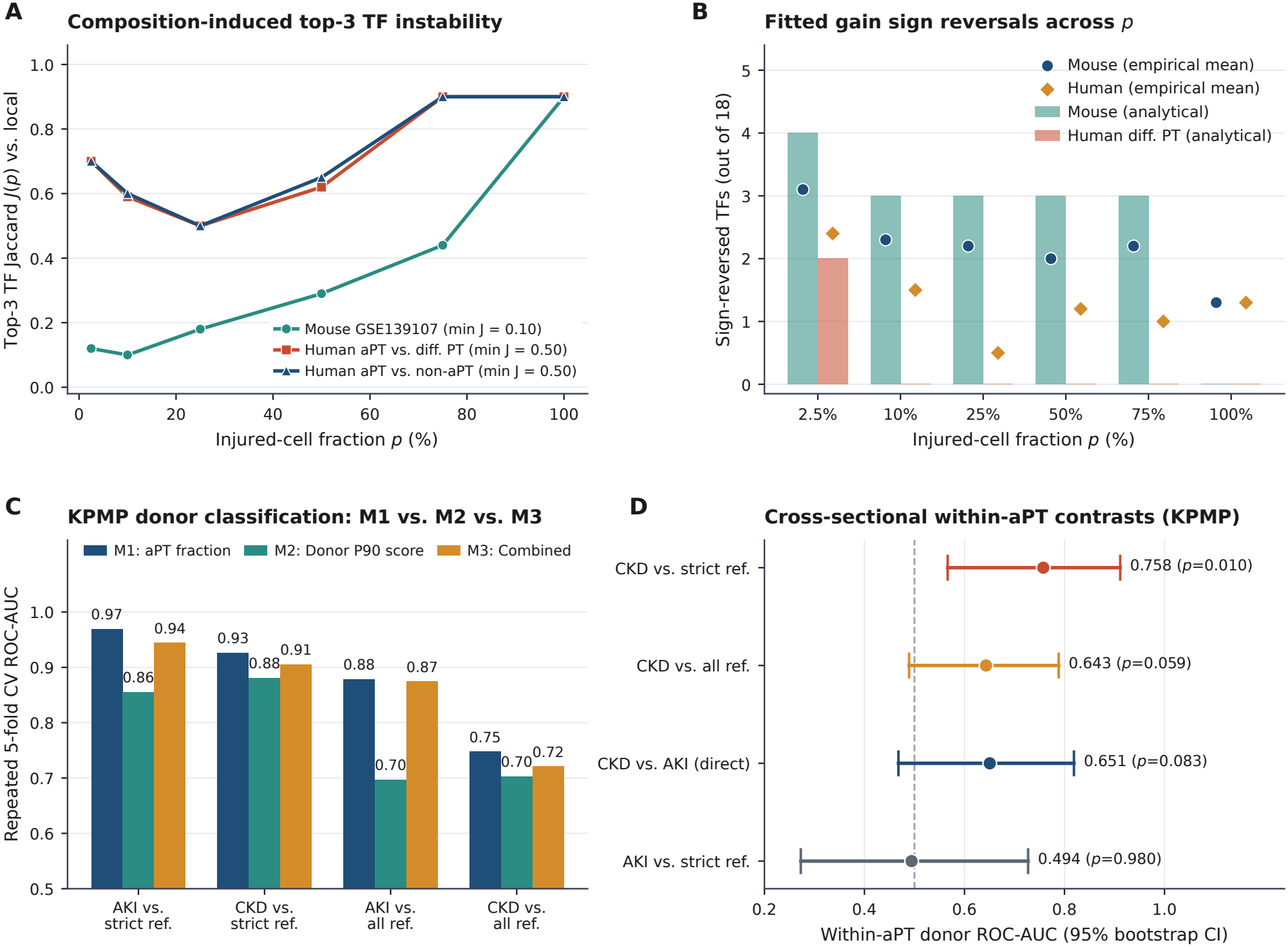
Composition-Induced TF Target Instability, KPMP Clinical Models, and Cross-Sectional Within-aPT Contrasts. (A) Top-3 TF Jaccard similarity *J* (*p*) between *N* = 1,000 sampled draws at injured fraction *p* (including *p* = 100% finite-sample subsamples) and the full local population (*p* = 1): Mouse GSE139107 drops to mean *J* = 0.10 (discrete 0.20), and Human KPMP drops to *J* = 0.50. (B) Number of TFs reversing fitted gain sign (*g*_*j*_ (*p*) *· g*_*j*_ (1) *<* 0) across *p* (up to 4/18 in Mouse: *GATA3, FOS, EGR1, RREB1* ; 2/18 in Human Diff. PT at 2.5%: *ESRRG, FOS* ; 500-iteration donor bootstrap shows substantial attenuation toward zero for *ESRRG* (flip probability 0.61; pooled CI straddles zero) while *FOS* and *EGR1* gains were close to zero and their signs varied across donor resamples). (C) Repeated stratified 5-fold CV (20 repeats) comparing *M*_1_ (*f*_aPT_ alone), 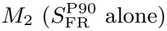, and *M*_3_ (combined) across KPMP clinical strata. (D) Cross-sectional within-aPT donor ROC-AUC (95% bootstrap CIs) comparing CKD (*n* = 39) vs. Strict Reference (*n* = 11; 0.758, *p* = 0.010), CKD vs. All Reference (*n* = 24; 0.643, *p* = 0.059), direct CKD vs. AKI (*n* = 16; 0.651, *p* = 0.083), and AKI vs. Strict Reference (*n* = 11; 0.494, *p* = 0.980).

Across equal-*N* (*N* = 1,000, 10 seeds) fixed-SD sweeps spanning *p* ∈ [2.5%, 100%], empirical draws converged closely to this exact population covariance identity across both species and both human reference strata (Figures 2B and 2C; verifying finite-sample convergence rather than out-of-sample prediction): Mouse GSE139107 ratios rose from 1.91×±0.16 (2.5%) to 2.42×±0.07 (25%) and 2.23×±0.09 (50%) before returning to 0.99×±0.05 (100%), matched analytically with *R*^2^ = 0.9625 (MAE = 0.067). Human KPMP aPT versus non-aPT moved from 0.92 × ±0.06 (2.5%) to 1.25 × ±0.06 (50%), matched with *R*^2^ = 0.9437 (MAE = 0.026); aPT versus differentiated PT-S1/S2/S3 spanned underestimation at low prevalence (0.79 × ±0.04 at 2.5%) to inflation at 50%–75% (1.33×–1.34×), matched with *R*^2^ = 0.9219 (MAE = 0.048). Under within-pool TF standardization, mouse ratios peaked at 3.00 × ±0.09 (50%), mirroring the opposite discrepancies between low-prevalence and balanced injury cohorts.

To isolate the separate contributions of (i) varying ridge scale *λ*(*p*), (ii) between-state mean shifts *p*(1 − *p*)Δ*µ*Δ*µ*^*⊤*^, and (iii) within-state covariance reweighting (1 − *p*)Σ_*H*_ + *p*Σ_*I*_, we compared three analytical variants across *p* ∈ {2.5%, 10%, 25%, 50%}: full pooled with varying *λ*(*p*), pooled with fixed *λ*_ref_ = *λ*(1), and state-centered (zeroing Δ*µ*) with fixed *λ*_ref_. Fixing *λ*(*p*) produced minimal changes across all kidney cohorts (Mouse GSE139107: 2.393× vs. 2.318× at *p* = 25%, 2.183× vs. 2.153× at *p* = 50%; KPMP aPT vs. non-aPT: 1.183× vs. 1.185× at 25%, 1.221× vs. 1.224× at 50%; KPMP aPT vs. differentiated PT: 1.153× vs. 1.151× at 25%, 1.257× vs. 1.257× at 50%). By contrast, removing the between-state mean-shift outer product completely eliminated capacity inflation and reduced ratios below unity across every tested *p* (Mouse: 0.444×–0.619×; KPMP non-aPT: 0.858×–0.924×; KPMP differentiated PT: 0.711×–0.844×), simultaneously restoring top-3 TF Jaccard similarity to 1.00 in KPMP differentiated PT across *p* = 2.5%–50% and raising Mouse rank correlation at *p* = 50% from *ρ* = 0.76 (3 flips) to *ρ* = 0.90 (0 flips). Under these observed empirical conditions (at fixed *λ*_ref_), removing the between-state mean-shift outer product eliminated capacity inflation and restored rank alignment, whereas within-state covariance reweighting accounted for baseline attenuation below unity (note that algebraically, zeroing Δ*µ* does not universally preclude capacity inflation when within-state cross-covariances differ markedly across states).

To test out-of-sample generalization beyond in-sample moments, we evaluated the analytical law across 30 random 50/50 KPMP donor splits, estimating pure moments (*µ*_*H*_, Σ_*H*_, *µ*_*I*_, Σ_*I*_) strictly on training donors and predicting empirical distortion curves on held-out test donors (Figure 2D). Across the full grid, the analytical predictor recovered unseen-donor curve shape with mean Pearson *r* = 0.838 ± 0.133 (MAE = 0.174 ± 0.073) for aPT versus non-aPT and *r* = 0.905 ± 0.060 (MAE = 0.183 ± 0.064) for aPT versus differentiated PT, while mean out-of-donor *R*^2^ was negative (−1.44 ± 2.14 and −0.40 ± 1.06). To evaluate endpoint-excluded (*p <* 1) generalization and diagnose why out-of-donor ratio *R*^2^ turns negative under strictly training-fitted TF scaling (conditional on the fixed 799-gene representation), we performed a separate 30-split KPMP replication across the five non-anchor mixture fractions (30 splits × 5 fractions = 150 evaluations per stratum; Stage 24 Audit C, Supplementary Table S6C). In this separate replication excluding *p* = 1, shape correlation strengthened to *r* = 0.938 (non-aPT) and *r* = 0.976 (differentiated PT) while mean predictive *R*^2^ remained negative (−2.723 and −0.445), with MAE comparable to a constant ratio of 1 (0.222 vs. flat-one 0.195, beating flat-one in 12*/*30 splits for non-aPT; 0.217 vs. 0.232, beating flat-one in 16*/*30 splits for differentiated PT). Decomposing empirical log-ratio mean squared error (MSE) and evaluating an oracle test-denominator substitution in this same replication confirmed that unseen-donor error in the local *p* = 1 denominator dominated combined numerator–denominator MSE in both aPT vs. differentiated PT (MSE_log den_ = 0.03363 vs. MSE_log num_ = 0.00775, cross-term +0.00538, total 0.04675; denominator share 81.27% of *N* + *D* and 71.93% of total MSE, with centered variance 0.03352 vs. squared log-bias 0.00011) and aPT vs. non-aPT (0.03363 vs. 0.00922, cross-term +0.00532, total 0.04816; denominator share 78.49% of *N* + *D* and 69.82% of total MSE; analytical test moments yielded 82.72% and 81.19%). As an explicit oracle diagnostic, substituting the unseen test-donor denominator into the training prediction lifted mean raw-scale empirical *R*^2^ from −0.445 to +0.753 (differentiated PT; analytical −0.463 → +0.791) and from −2.723 to +0.291 (non-aPT; analytical −2.518 → +0.419). Training-donor moments therefore track the qualitative shape of distortion curves in unseen donors without establishing accurate prediction of absolute distortion levels absent cohort calibration.

### 2.3 Cell-state composition destabilizes prioritized TF targets, reverses gain signs, and matches or exceeds whole-donor score discrimination

Because Equations 2–3 alter the entire gain vector *g*(*p*) = *B*(*p*)^*⊤*^*w* rather than merely scaling its norm, we tested whether varying the injured-cell fraction *p* changes *which* candidate factors rank highest or reverses their fitted TF gain signs (*g*_*j*_(*p*) · *g*_*j*_(1) *<* 0; Figure 3A–B). In Mouse GSE139107, local (*p* = 1.0) regression nominated *PPARA, ESRRG*, and *NFAT5* as the top-3 targets. Under pooled regression at *p* = 10%–50%, however, pooling shifted the top-3 ranked factors to *CREB5, NFAT5*, and *STAT3* /*RELB*, driving empirical top-3 Jaccard similarity averaged across draws down to 0.10–0.29 (discrete analytical value 0.20, i.e., one shared factor among three; rank Spearman *ρ* falling to 0.23 at *p* = 2.5%). Pooling also induced sign reversals in up to 4 of 18 TFs analytically (*GATA3, FOS, EGR1* across *p* = 10%–75%, plus *RREB1* at *p* = 2.5%; empirical mean 2.0–3.1 sign flips). In Human KPMP (aPT vs. differentiated PT), local top-3 targets (*NFAT5, PPARA, HNF4A*) shifted to incorporate *CREB5* at *p* = 10%–50% (top-3 Jaccard dropping to 0.50), with 2 TFs (*ESRRG, FOS*) reversing sign analytically at *p* = 2.5% (empirical mean 2.4 flips).

To confirm that these ranking and sign shifts are not artifacts of TF inclusion in PCA or finite-sample variance at small *n*_*I*_ = *Np*, we performed three targeted controls. First, under the strict 781-gene non-TF PCA representation, composition-driven distortion and target instability persisted in both species (Mouse: ratio 1.910× at *p* = 2.5% and 2.251× at *p* = 50%, top-3 Jaccard 0.00–0.20, 5 sign flips at 2.5% [*ESRRG, GATA3, HIVEP2, FOS, SMAD3*]; KPMP differentiated PT: ratio 0.746× at 2.5% and 1.393× at 50%, Jaccard 0.50, 3 sign flips [*ESRRG, STAT3, SMAD3*]). Second, comparing equal-*N* pooled mixtures (*N* = 1,000) against sample-size-matched pure-injured subsamples (*n*_*I*_ = *Np* injured cells alone) separated finite-sample noise from mixture bias: in Mouse GSE139107, pure-*n*_*I*_ subsamples achieved higher top-3 Jaccard overlap with the full local ranking at every *p* ≤ 75% (0.240 vs. 0.120 at *n*_*I*_ = 25; 0.390 vs. 0.100 at *n*_*I*_ = 100; 0.460 vs. 0.180 at *n*_*I*_ = 250; 0.700 vs. 0.290 at *n*_*I*_ = 500; 0.850 vs. 0.440 at *n*_*I*_ = 750); in KPMP differentiated PT, at fixed total *N* = 1,000, pooling stabilized variance at extreme scarcity (*n*_*I*_ = 25: Jaccard 0.700 pooled vs. 0.240 pure; *n*_*I*_ = 100: 0.590 vs. 0.330), whereas pure-*n*_*I*_ subsamples outperformed pooling once *n*_*I*_ ≥ 250 (0.600 vs. 0.500 at *n*_*I*_ = 250; 0.900 vs. 0.620 at *n*_*I*_ = 500). Because fixed-*N* sweeps confound *n*_*I*_ = *Np* with *p* and reuse cells from the full reference population, we performed an independent-reference donor-split benchmark with donor-disjoint downstream estimation and TF standardization (conditional on the fixed 799-gene representation) across 30 random 50/50 KPMP donor splits (39 Reference Donors vs. 40 Estimation Donors; TF standard deviations fitted exclusively on Estimation Donors and applied identically to both halves), pairing identical focal injured draws (*n*_*I*_ ∈ {25, 50, 100, 250, 500}) with independently varied reference pool sizes (*n*_*H*_ ∈ {250, 500, 1,000, 2,000}; complete 40-setting grid in Supplementary Table S6A). Across the 30 splits, the split-half aPT reference-vs.-reference target itself was highly stable (mean top-3 Jaccard 1.000, full-18-TF *ρ* = 0.838, mean sign disagreements 1.60). Evaluating focal-only versus pooled estimators against this disjoint estimated aPT reference revealed a clear objective-dependent trade-off: for mean top-3 Jaccard overlap, pooling won 8*/*8 settings at *n*_*I*_ = 25 (Δ*J* ∈ [−0.587, −0.143]) and 8*/*8 at *n*_*I*_ = 50 ([−0.487, −0.157]), 6*/*8 at *n*_*I*_ = 100 (1 tie, 1 focal win; [−0.253, +0.020]), and 5*/*8 at *n*_*I*_ = 250 (3 focal wins; [−0.040, +0.070], all nominal *p* ≥ 0.075), whereas focal-only estimation achieved higher mean top-3 overlap than pooling in all 8*/*8 settings at *n*_*I*_ = 500 (Δ*J* ∈ [+0.070, +0.267], with paired median Δ*J* = 0.00 in 5*/*8 settings owing to discrete Jaccard ties and +0.40 to +0.50 in 3*/*8; across the six *n*_*H*_ ≥ 500 settings, nominal split-conditional Wilcoxon *p* ≤ 0.0044, with 3*/*6 surviving 40-test Holm adjustment: differentiated PT *n*_*H*_ = 2,000 [17*/*12*/*1 wins/ties/losses, median +0.50, *p*_Holm_ = 0.0075], non-aPT *n*_*H*_ = 1,000 [14*/*15*/*1, median 0.00, *p*_Holm_ = 0.026], and non-aPT *n*_*H*_ = 2,000 [16*/*14*/*0, median +0.50, *p*_Holm_ = 0.0021]; at *n*_*H*_ = 250, nominal *p* = 0.227 and 0.141). Crucially, superiority over pooling does not imply superiority over every baseline: a reference-only (*H*-only) baseline showed that differentiated PT alone already shared substantial top-3 overlap with the aPT reference (*J*_*H*-only_ = 0.740–0.950 at *n*_*H*_ ≥ 1,000, reaching 0.883 at (*n*_*I*_ = 500, *n*_*H*_ = 2,000) versus focal-only 0.800 and pooled 0.540), explaining pooling’s high top-3 overlap at *n*_*I*_ ≤ 50; by contrast, against all non-aPT (*J*_*H*-only_ = 0.410–0.650), focal-only estimation at *n*_*I*_ = 500 (*J* = 0.800) surpassed both pooling (0.533–0.730) and *H*-only. Conversely, pooled estimation retained higher mean full-18-TF Spearman *ρ* and fewer mean sign disagreements across all 40*/*40 settings; the preferred estimator therefore depends explicitly on which feature of the fitted ranking is targeted. Reconciling analytical sign reversals under Proposition 2 using the exact same primary pre-*L*_2_ TF specification as Figures 2–3 (and reporting post-*L*_2_ TF scaling as a labeled sensitivity; Supplementary Table S6B) confirmed that both mechanisms operate and can reinforce or cancel one another: in Mouse GSE139107, within-state covariance mixing 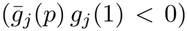 drove 4 flips at *p* = 2.5% (with *FOS* uniquely flipped by the rank-one update; 4 total: *GATA3, RREB1, FOS, EGR1*), whereas the rank-one update uniquely drove 2*/*3 flips at *p* = 10% (*FOS, EGR1*) and all 3*/*3 flips at *p* = 25%–75% (*GATA3, FOS, EGR1*); in KPMP differentiated PT, both analytical flips at *p* = 2.5% (*ESRRG, FOS*) arose via within-state covariance reweighting, while at *p* = 10%–75% the rank-one update cancelled within-state flips to yield 0 net reversals (and 0 net reversals across all *p* in non-aPT). Third, a 500-iteration donor-level bootstrap in KPMP (aPT vs. differentiated PT) separated full-dataset point estimates from donor sampling uncertainty: *ESRRG* exhibited substantial attenuation of its negative local gain (bootstrap mean *g*(1) = −0.129, 95% CI [−0.168, −0.088]; full-data Stage 24 estimate −0.132) toward zero under pooling (bootstrap mean *g*(2.5%) = +0.006, 95% CI [−0.040, +0.051], bootstrap flip probability 0.61, leaving the pooled sign uncertain), whereas bootstrap mean summaries for *FOS* (−0.005 [−0.042, +0.025] → −0.001 [−0.059, +0.038], flip probability 0.49, despite its full-data analytical sign reversal) and *EGR1* (+0.020 [−0.003, +0.040] → +0.002 [−0.060, +0.044], flip probability 0.43) straddled zero. (Note that at *p* = 100%, empirical draws still subsample *N* = 1,000 injured cells relative to the full focal population, so finite-sample variance yields mean Jaccard 0.90 at *p* = 100% in Figure 3A and 0.768–0.838 in human lung below.) Thus, cell-state composition is not a benign scalar rescaling: it directly alters ranked candidate factors and can attenuate or invert fitted TF gain signs (quantities that do not by themselves establish causal therapeutic directions).

Cell-state composition exerts a parallel confounding effect at the whole-biopsy donor level. Because donor-level transcriptional scores could reflect the fraction of injured aPT nuclei (*f*_aPT_) in each biopsy, we benchmarked clinical logistic models using repeated stratified 5-fold cross-validation (20 repeats; Figure 3C) comparing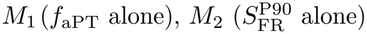, and 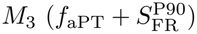. Across all whole-donor comparisons, injured-cell fraction (*f*_aPT_) matched or exceeded whole-donor score discrimination 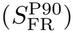 and adding 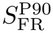 did not improve mean test-fold CV AUC: for AKI versus Strict Healthy (*n* = 11), *M*_1_ = 0.969, *M*_2_ = 0.855, *M*_3_ = 0.944; for CKD versus Strict Healthy, *M*_1_ = 0.926, *M*_2_ = 0.881, *M*_3_ = 0.905; for AKI versus All Reference (*n* = 24), *M*_1_ = 0.878, *M*_2_ = 0.697, *M*_3_ = 0.874; and for CKD versus All Reference, *M*_1_ = 0.748, *M*_2_ = 0.703, *M*_3_ = 0.721. Separately, paired donor-bootstrap 95% CIs on the raw score difference 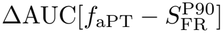 were [+0.011, +0.290] (AKI vs. Strict), [−0.040, +0.194] (CKD vs. Strict), [+0.049, +0.310] (AKI vs. All Ref.), and [−0.052, +0.141] (CKD vs. All Ref.). Restricting scoring to **within-aPT nuclei** per donor (Figure 3D), we detected no clear difference between AKI (*n* = 16) and Strict Healthy Reference donors (*n* = 11; AUC = 0.494, 95% CI 0.273–0.727, *p* = 0.980; mean 4.57 vs. 4.66). CKD donors (*n* = 39) exhibited higher within-aPT scores than Strict Healthy Reference (AUC = 0.758, CI 0.566–0.911, *p* = 0.010; mean 5.00 vs. 4.66), though this contrast attenuated under the broader All Reference definition (AUC = 0.643, *p* = 0.059). In a direct within-aPT comparison between CKD (*n* = 39) and AKI (*n* = 16), separation was modest and did not reach conventional significance (AUC = 0.651, *p* = 0.083; AUC = 0.648, *p* = 0.099 restricting to the 33 CKD and 16 AKI donors with ≥ 20 aPT nuclei). Because KPMP biopsies are cross-sectional, these associations motivate longitudinal follow-up rather than establishing temporal progression.

### 2.4 Independent human kidney cohorts reveal cohort-dependent transfer performance

To test whether cross-species scoring, cross-sectional disease discrimination and within-state score differences, and the mixture-covariance law generalize to unseen external human cohorts, we audited two external human kidney cohorts that played zero role in model training or preprocessing (Figure 4): (i) human kidney cortex snRNA-seq from Wilson et al. [9] (11,478 PT nuclei across 11 donors: 5 diabetic kidney disease [DKD] vs. 6 normal/control; author-annotated 9,901 *PT* vs. 1,577 PT_VCAM1_), and (ii) independent European whole-cell FACS-sorted CD10^+^ PT scRNA-seq from Kuppe et al. [6] (31,875 PT cells across 8 donors: 3 CKD [`CDp1,2,7; 3,840 cells`] vs. 5 healthy [`CDp3,4,5,6,8;` 28,035 cells]; 1,528 VCAM1^+^ cells, 4.8%). Alongside the primary 799-gene frozen mouse *L*_2_-PCA model, we fitted a **Mouse-HVG + 18-TF** frozen model ranking the top 1,000 highest-variance genes exclusively in murine GSE139107 and appending the fixed 18-TF candidate panel from the shared analysis (1,005 genes total).

**Figure 4:**
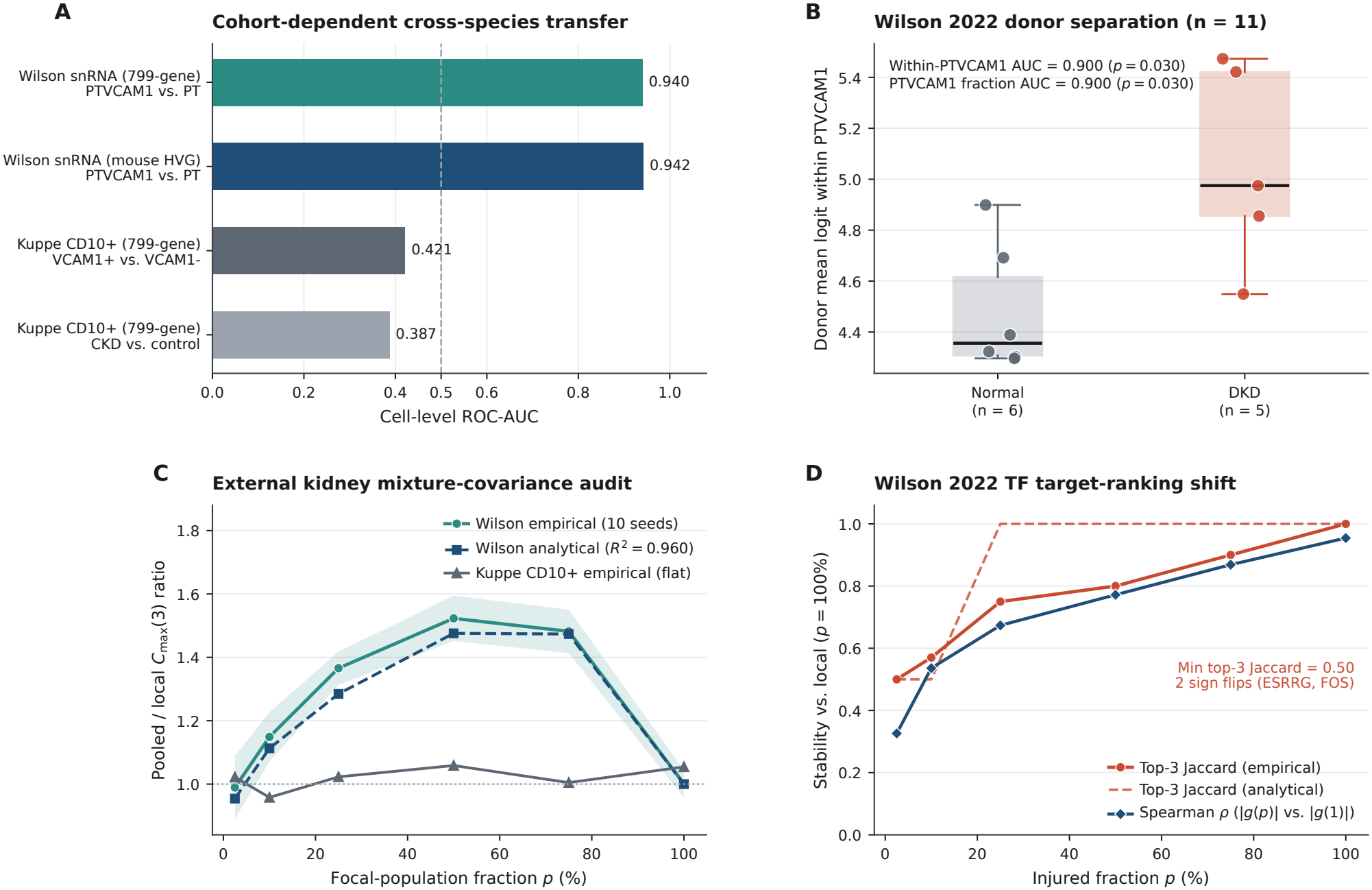
External Human Kidney Validation Reveals Cohort-Dependent Transfer Performance (Wilson et al. 2022 and Kuppe et al. 2021). (A) Cell-level ROC-AUC in Wilson 2022 snRNA-seq (PT_VCAM1_ vs. *PT* : 0.940 for 799-gene; 0.942 for 1,005-gene Mouse-HVG + 18-TF) and Kuppe 2021 CD10^+^ scRNA-seq (799-gene: 0.421 for VCAM1^+^ vs. VCAM1^*−*^ and 0.387 for CKD vs. Control; 1,005-gene values 0.465 and 0.468 reported in text). (B) Donor mean FR logit within PT_VCAM1_ nuclei across all 11 Wilson 2022 donors (*n* = 6 Normal vs. *n* = 5 DKD; *≥* 5 PT_VCAM1_ nuclei per donor; within-PT_VCAM1_ AUC = 0.900, *p* = 0.030; additional donor metrics reported in text). (C) Closed-form mixture-covariance law vs. 10-seed empirical sweep in Wilson 2022 (799-gene model; *R*^2^ = 0.960, MAE = 0.035) alongside the flat Kuppe 2021 CD10^+^ CKD curve (MAE = 0.077). (D) Composition-induced TF target-ranking shift in Wilson 2022 showing top-3 Jaccard falling to 0.50, Spearman *ρ* falling to 0.33–0.37, and 2 analytical sign flips (*ESRRG, FOS*) at low *p*.

In independent human snRNA-seq (Wilson et al. [9]), the frozen mouse-derived classifier retained high cell-state discrimination (Figure 4A–D; Table 1). Cell-level discrimination of PT_VCAM1_ from *PT* reached ROC-AUC = 0.9400 under the primary 799-gene model (799*/*799 overlap) and ROC-AUC = 0.9423 under the strict Mouse-Only HVG model (896*/*1,005 overlap), showing that external Wilson cell discrimination was virtually identical under both panels (neither external cohort informed feature selection or fitting). At the donor level (5 DKD vs. 6 Normal; nominal exploratory comparisons, Figure 4B), whole-donor mean FR logit was diluted by healthy PT abundance (AUC = 0.600, nominal *p* = 0.662), whereas upper-tail 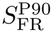(AUC = 0.867, p = 0.052), PT_VCAM1_ fraction (AUC = 0.900, *p* = 0.030; 34.2% vs. 10.2%), and within-PT_VCAM1_ mean FR logit (AUC = 0.900, *p* = 0.030; 5.05 vs. 4.48) separated DKD from normal biopsies, consistent with disease-associated transcriptional differences within injured PT nuclei. Furthermore, the closed-form mixture-covariance law accurately predicted the 10-seed empirical sweep in Wilson et al. (*R*^2^ = 0.9596, MAE = 0.0348; peaking at 1.52 × ±0.07 empirical vs. 1.48× analytical at *p* = 50%; Figure 4C), while pooling drove top-3 TF Jaccard similarity down to 0.50 at *p* = 2.5%–10% (shifting top-3 from *PPARA/NFAT5/HNF4A* to *NFAT5/HNF4A/KLF6*, Spearman *ρ* falling to 0.37 analytical / 0.33 empirical) and induced 2 analytical sign flips (*ESRRG, FOS* ; Figure 4D).

By contrast, applying the exact same frozen snRNA-seq mouse models to FACS-sorted CD10^+^ whole-cell scRNA-seq (Kuppe et al. [6]; 701*/*799 primary overlap, 837*/*1,005 mouse-only overlap) yielded substantially lower transfer performance (Figure 4A, C). Cell-level discrimination failed for both VCAM1^+^ versus VCAM1^*−*^ PT (AUC = 0.4210 primary; 0.4645 mouse-only) and CKD versus Healthy (AUC = 0.3869 primary; 0.4678 mouse-only), and donor-level separation was non-significant (3 CKD vs. 5 Healthy: mean FR AUC = 0.667, *p* = 0.571; P90 AUC = 0.533, *p* = 1.00). Across all seven `Annotation.Level.3` clusters in Kuppe et al., cluster mean FR logits were tightly compressed between 2.67 and 3.11 and mean *HAVCR1* expression was near zero (0.0000–0.0036). In the presence of weak or reversed discrimination along the transferred score direction, the mixture-covariance curve flattened near unity (0.96×–1.06× for CKD vs. Healthy, MAE = 0.0772, *R*^2^ = −6.86; 1.01×–1.22× for VCAM1^+^ vs. VCAM1^*−*^, MAE = 0.0432, *R*^2^ = 0.464; Figure 4C), while weak local signal yielded high TF ranking noise (top-3 Jaccard 0.50, up to 7–8 sign flips). Because Wilson and Kuppe differ jointly in CD10^+^ sorting, single-nucleus versus single-cell chemistry, label definitions, and case mix, their individual contributions cannot be isolated from these two cohorts alone; together, they indicate that transfer depends strongly on cohort and assay compatibility.

### 2.5 A lung model shows composition-sensitive rankings and state-dependent prediction across donors

We fitted a separate lung model to test whether cell composition also affects inferred reachability outside the kidney (Natri et al. [32], GSE227136; Figure 5). This evaluates generality of the mathematical framework rather than direct transfer of kidney parameters. The Natri et al. expression object contained 471,905 cells from 119 donor identifiers. Of these, 118 contributed 49,808 alveolar epithelial cells, including 42,420 alveolar type 2 (*AT2*), 5,104 *Transitional AT2*, and 2,284 KRT5^*−*^KRT17^+^ cells (referred to below as KRT17; one donor, TILD074, had zero alveolar cells; the published genetic study reported 114 individuals). Across 30 stratified 50/50 donor splits, the top 1,000 genes by sparse training-donor variance (across all 31,432 features), 30D *L*_2_-PCA, and a balanced logistic classifier separating Control *AT2* from KRT17 were fitted on training donors and evaluated across 18 canonical alveolar and aberrant-basaloid TFs (*NKX2-1, FOXA2, CEBPA, ETV5, KLF5, GATA6, TP63, SOX9, SOX4, KLF6, HMGA2, SMAD3, NFKB1, STAT3, ATF3, FOS, JUN, EGR1*).

**Figure 5:**
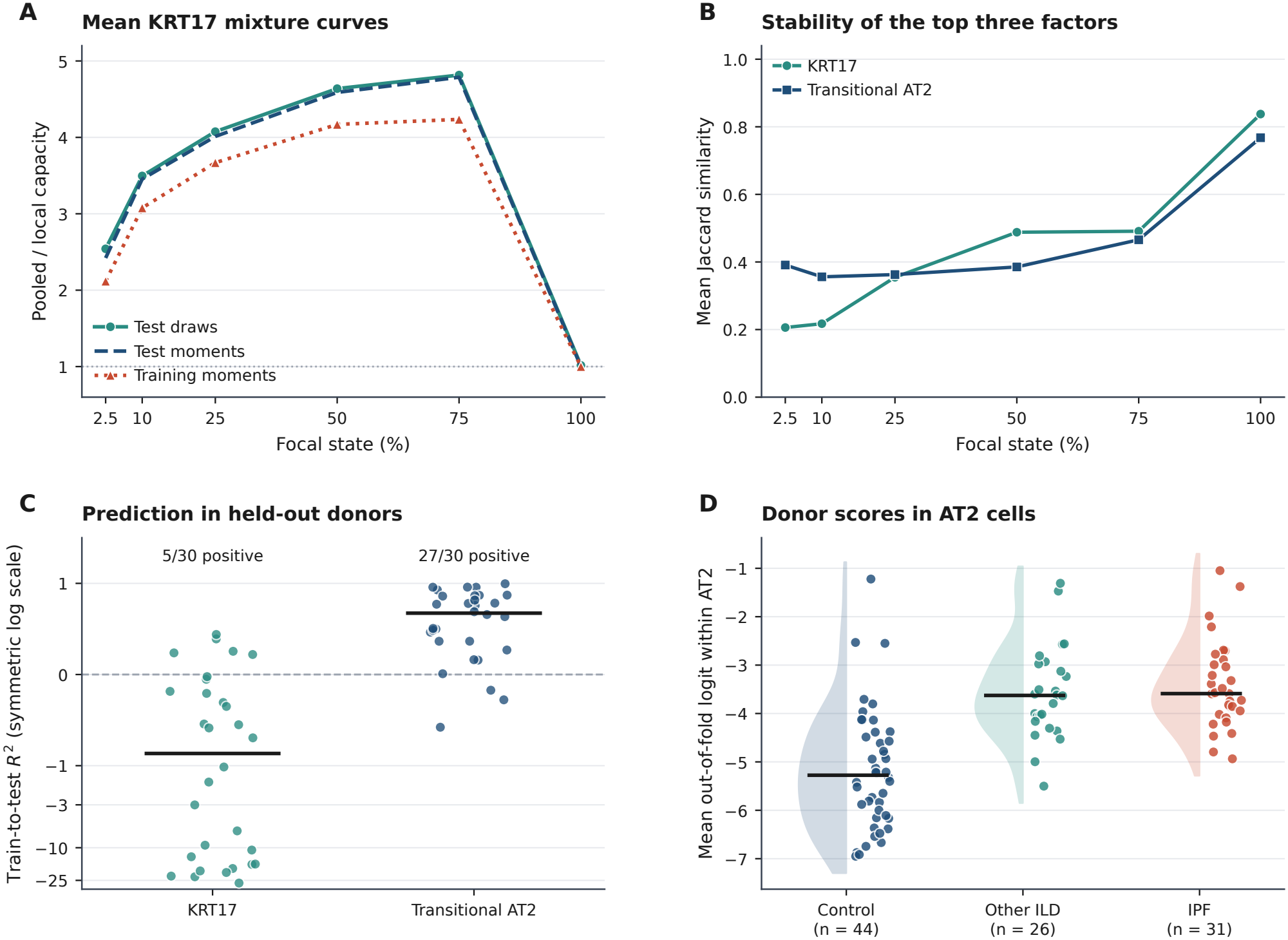
Composition Sensitivity and Prediction Across Human Lung Donors (Natri et al. 2024; 49,808 Alveolar Cells, 118 Donors). (A) Mean KRT17 capacity ratios across 30 donor splits for sampled test mixtures and analytical predictions from test or training moments. (B) Mean top-3 TF Jaccard overlap between sampled mixtures (*N* = 1,000 draws, including *p* = 100% subsamples) and the full test focal state for KRT17 and *Transitional AT2*. (C) Split-level train-to-test *R*^2^ distribution across 30 overlapping donor splits on a symmetric log scale (linear within [*−*1, 1], logarithmic beyond; 5*/*30 positive for KRT17, 27*/*30 positive for *Transitional AT2*); metrics were computed per split before averaging. Panels A–C use cell-weighted sampling. (D) Donor mean out-of-fold logit within *AT2* cells among donors with *≥* 20 selected epithelial cells (*n* = 44 Control, *n* = 26 Other ILD, *n* = 31 IPF). Horizontal bars in C and D indicate medians.

Across 30 donor splits, empirical *N* = 1,000 draws within each held-out test partition converged closely to the exact test-population covariance identity for both KRT17 and *Transitional AT2* (mean 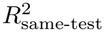 of 0.995 and 0.991, respectively). Mechanism decomposition across the 30 held-out splits reproduced the exact kidney pattern: fixing *λ*(*p*) at *λ*_ref_ had negligible impact (KRT17 at *p* = 50%: 4.589× vs. 4.540×; *Transitional AT2* : 2.194× vs. 2.187×), whereas removing the between-state mean-shift outer product (Δ*μ*) collapsed capacity inflation down to 1.025× (KRT17) and 0.848× (*Transitional AT2*) at *p* = 50% while improving top-3 Jaccard (0.480→0.640 and 0.400→0.637) and Spearman *ρ* (0.519→0.675 and 0.818→0.927).

Pooling altered which factors ranked highest: in the KRT17 comparison, mean overlap of the top three ranked factors with the full focal-state ranking, measured by Jaccard similarity, was 0.206 at *p* = 2.5%, 0.217 at *p* = 10%, 0.355 at *p* = 25%, 0.488 at *p* = 50%, and 0.491 at *p* = 75% (0.144 and 0.163 at 2.5%–10% under equal-donor test resampling; Figure 5A–B; in the separate sample-size-matched ablation, pure-*n*_*I*_ subsamples outperformed pooled mixtures across every *p* ≥ 10%, with cell-weighted KRT17 Jaccard 0.434 vs. 0.213 at *n*_*I*_ = 100, 0.557 vs. 0.347 at *n*_*I*_ = 250, 0.719 vs. 0.489 at *n*_*I*_ = 500, 0.783 vs. 0.499 at *n*_*I*_ = 750, and sign flips dropping from 3.26–3.51 to 1.28–2.91; equal-donor KRT17: 0.636 vs. 0.381 at *n*_*I*_ = 500). For *Transitional AT2*, primary cell-weighted overlap was 0.391 at *p* = 2.5% (0.356–0.466 across 10%–75%), and in the matched ablation pooling exceeded pure-*n*_*I*_ only at *n*_*I*_ = 25 (0.382 vs. 0.179 cell-weighted; 0.313 vs. 0.195 donor-weighted), while pure-*n*_*I*_ subsamples dominated from *n*_*I*_ = 100 through 750 (0.563 vs. 0.353 at *n*_*I*_ = 250; 0.632 vs. 0.381 at *n*_*I*_ = 500). For KRT17 at *p* = 2.5% (comparing the pooled test-moment gain against the same test split’s KRT17-only gain), sign reversals occurred across both small-magnitude factors (*FOXA2:* 60% of splits, mean |*g*| = 0.019; *NFKB1:* 57%, |*g*| = 0.058; *GATA6:* 47%, |*g*| = 0.069) and larger-magnitude factors (*KLF5:* 50%, |*g*| = 0.087; *FOS:* 37%, |*g*| = 0.277; *SMAD3:* 30%, |*g*| = 0.133).

Prediction from training-donor moments differed between states (Figure 5C; Table 1 and Supplementary Table S2). Under cell-weighted sampling, KRT17 curves had high mean correlation (*r* = 0.983) but poor agreement in absolute magnitude (mean *R*^2^ = −6.911, median −0.866, positive in 5*/*30 splits), showing that high cross-donor shape correlation did not ensure accurate prediction of absolute capacity ratios. For *Transitional AT2*, mean *r* was 0.974 and mean *R*^2^ was +0.547 (median 0.673, positive in 27*/*30 splits). Mean absolute errors were 1.879 and 0.251, compared with 2.432 and 0.683 for a constant ratio of 1; the prediction improved on this flat baseline in 17*/*30 and 30*/*30 splits, respectively. Excluding the pure-state endpoint (*p* = 1) reduced mean *R*^2^ to −15.116 (KRT17) and +0.269 (*Transitional AT2*). When test cells were resampled with equal expected weight per donor within each state (which jointly changes donor weights, sampling with replacement, and the local *p* = 1 denominator while keeping training moments cell-weighted), mean *R*^2^ was −0.216 for KRT17 and −1.664 for *Transitional AT2*.

One Control donor (VUHD117) contributed 302 of 328 (92.1%) Control KRT17 cells, and one ILD donor (VUILD108) contributed 1,894 of 5,104 (37.1%) *Transitional AT2* cells. In exploratory refits regenerating splits after excluding the first donor, the second donor, or both (Supplementary Table S2), mean cell-weighted KRT17 *R*^2^ was +0.519, −11.460, and +0.685, respectively; corresponding values for *Transitional AT2* were +0.452, +0.763, and +0.703. The primary model included a mean of 8.63 of the 18 candidate factors among the 1,000 PCA genes across the 30 half-splits (8.69 across all 35 fits). Separating the feature and state restrictions across 30 splits confirmed that neither drove the findings (Supplementary Table S2): excluding all 18 TFs from PCA alone preserved cell AUCs (0.9998 KRT17, 0.9889 *Transitional AT2*), OOD correlations (*r* = 0.973–0.987), and cell-weighted *R*^2^ (−7.752 KRT17, +0.484 *Transitional AT2*); excluding *Transitional AT2* from PCA alone likewise preserved cell AUCs (0.9999, 0.9888), OOD correlations (*r* = 0.973–0.987), and yielded cell-weighted *R*^2^ of −5.117 (KRT17, equal-donor −0.059) and +0.524 (*Transitional AT2*); and the joint restriction yielded −5.704 and +0.501.

Among 101 donors with at least 20 alveolar epithelial cells (31 IPF, 26 other ILD, 44 Control), 5-fold out-of-donor P90 logits separated IPF from Control with AUC = 0.925 (95% conditional bootstrap CI 0.863–0.972, *p* = 4.52 × 10^*−*10^; All ILD AUC = 0.912), comparable to KRT17 fraction (AUC = 0.933, CI 0.867–0.985, *p* = 1.37 × 10^*−*11^). Mean out-of-donor control-*AT2*-versus-KRT17 score restricted to *AT2*-annotated cells (noting that 85.6% of KRT17 training cells originate from non-control donors, so diagnosis and state enter the training contrast jointly) yielded AUC = 0.887 (CI 0.803–0.955, *p* = 1.38 × 10^*−*8^; Figure 5D; All ILD AUC = 0.875), remained stable at ≥ 20 *AT2* (AUC = 0.891), ≥ 50 *AT2* (AUC = 0.896), under TF-only exclusion (AUC = 0.888), transitional-only exclusion (AUC = 0.892), and joint restriction (AUC = 0.893), and reached 0.937 when excluding VUHD117. Metadata auditing found no evidence of a `Processing_site` difference between control and disease donors (*χ*^2^ *p* = 0.972) but differing `Sample_Source` (*p* = 1.3 × 10^*−*10^) and `is_primary_data` (*p* = 7.0 × 10^*−*4^) across groups. To provide a within-source sensitivity analysis, we performed a Vanderbilt-only full refit (re-running train-only HVG selection, 30D *L*_2_-PCA, logistic classification, 30 donor splits, and 5-fold OOF strictly within `Vanderbilt-`source donors ; 39,538 cells, 72 donors: 33 Control, 22 IPF, 17 other ILD; *n* = 61 with ≥ 20 alveolar cells; Supplementary Table S2). Discrimination and composition behavior replicated cleanly: cell AUCs remained 0.9998 (KRT17) and 0.9879 (*Transitional AT2*), 5-fold OOF donor AUCs reached 0.922 (P90, *p <* 10^*−*4^), 0.955 (KRT17 fraction, *p <* 10^*−*4^), and 0.833 (within-*AT2, p* = 2.0 × 10^*−*4^; all-ILD 0.851), while same-test mixture *R*^2^ remained 0.992–0.993 and equal-donor out-of-donor *R*^2^ remained negative (−6.311 KRT17, −2.859 *Transitional AT2*). These summaries describe cross-sectional associations.

### 2.6 Five human perturbation contrasts show heterogeneous estimated alignment sensitive to mean-centering

Because observational operators *B* ∈ ℝ^30*×*18^ capture expression associations rather than guaranteed causal effects, we projected all five empirical human single-TF perturbation experiments from two bulk RNA-seq studies conducted by the Humphreys laboratory onto the frozen 30D mouse *L*_2_-PCA representation (biological replicate counts; Methods): 3D human kidney organoid *HNF4A*-KO (*n* = 6 vs. 6, GSE226439 [33]) and 2D primary human RPTEC knockdowns *siPPARA, siHIVEP2, siNFAT5*, and *siCREB5* (*n* = 3 vs. 3 each, GSE220222 [14]; Figure 6A).

**Figure 6:**
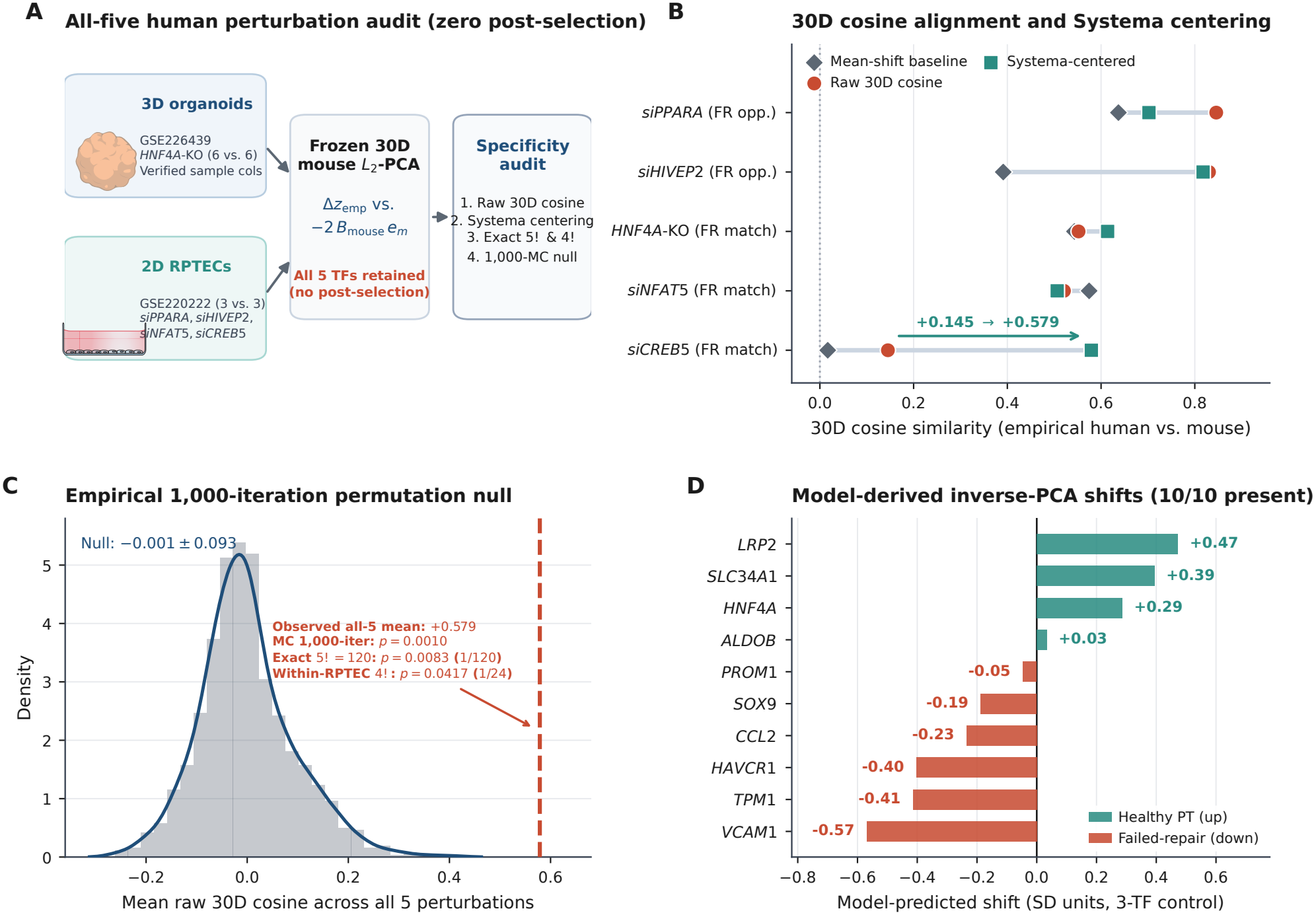
Five Human Perturbation Contrasts and Permutation Specificity Audit. (A) Validation workflow projecting all five human perturbations (GSE226439 organoids and GSE220222 primary RPTECs, both from the Humphreys laboratory; `sample.*` replicates) onto frozen 30D mouse *L*_2_-PCA with zero post-selection. (B) 30D cosine similarity across all five TFs showing full-set shared mean-shift baselines (slate diamonds; strict LOO mean-shift baseline averages +0.052, see text), raw 30D cosine (crimson circles), and Systema-inspired mean-centered cosine (teal squares; algebraically identical under LOO centering, mean +0.644). (C) Empirical histogram of the 1,000-iteration full-column Monte Carlo permutation null (mean *−*0.001 *±* 0.093) versus observed all-5 mean (+0.579; MC *p* = 0.0010, exact 5! = 120 *p* = 0.0083, exploratory within-RPTEC 4! = 24 *p* = 0.0417). (D) Internal model-derived inverse-PCA reconstruction on all Day 14 *NewPT2* cells in *z*-PCA for the 10 canonical PT and failed-repair markers present in the 799-gene set (10*/*10 aligned).

Evaluating all five TFs together without post-selection revealed heterogeneous raw 30D cosine similarity between empirical human shifts Δ*z*_emp_ and mouse-trained predictions −2*B*_mouse_*e*_*m*_ (Figure 6B): *siPPARA* (+0.846), *siHIVEP2* (+0.830), *HNF4A*-KO (+0.552; FR logit direction matched), *siNFAT5* (+0.521; FR logit direction matched), and *siCREB5* (+0.145; FR logit direction matched). Across all five perturbations jointly, the mean raw 30D cosine was +0.5788. Because *HNF4A*-KO was assayed in 3D organoids whereas the four knockdowns were assayed in 2D primary RPTECs, the assay-respecting permutation test fixes *HNF4A* and enumerates all 4! = 24 assignments across the four RPTEC knockdowns: conditional on RPTEC target exchangeability, the observed uncentered assignment ranked first (mean +0.5855 across the four RPTEC contrasts, exact one-sided *p* = 1*/*24 = 0.0417; null +0.182 ± 0.154). Under unrestricted enumeration of all 5! = 120 assignments across both assays, the observed assignment also ranked first (*p* = 1*/*120 = 0.00833; null +0.099 ± 0.147). Because the 799-gene embedding includes the 18 candidate TFs, these cosines evaluate whole-profile alignment including the perturbed transcript rather than isolating purely downstream targets. A 1,000-iteration full-column Monte Carlo permutation test across all 18 columns of *B*_mouse_ confirmed *p* = (*b* + 1)*/*(*N* + 1) = 0.0010 (null −0.001 ± 0.093; Figure 6C). Leave-one-TF-out mean raw cosines ranged from +0.512 (dropping *PPARA*) to +0.687 (dropping *CREB5*).

Applying Systema-inspired shared mean-shift centering across all five experiments [28] demonstrated strong sensitivity of perturbation alignment to systematic in vitro variation: after subtracting the shared perturbation mean shift, *siCREB5* alignment rose from +0.145 to +0.579, alongside *siHIVEP2* (+0.818), *siPPARA* (+0.702), *HNF4A*-KO (+0.614), and *siNFAT5* (+0.506; mean +0.644; Figure 6B). To eliminate self-contribution from the shared-mean baseline in this five-perturbation set, we evaluated strict leave-one-perturbation-out (LOO) centering, computing the mean-shift vector for each target perturbation *m* strictly from the remaining four contrasts. Because 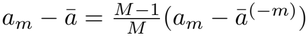 for any *M* vectors and cosine similarity is invariant to positive scalar rescaling 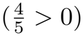, the LOO-centered residual cosines are algebraically identical to the full-set-centered cosines above (mean +0.644; an identity rather than a separate validation), whereas on the common raw empirical target the uncentered model prediction (mean +0.579) substantially exceeded the strict LOO shared mean-shift baseline (mean +0.052: *HNF4A* −0.023, *NFAT5* +0.200, *PPARA* +0.146, *HIVEP2* +0.080, *CREB5* −0.141; versus full-set mean-shift diamonds in Figure 6B). These five bulk contrasts evaluate 30D expression-profile alignment rather than directly validating composition-dependent TF ranking recovery. Three of five predicted scalar FR-logit shifts agreed in direction with measured changes (*HNF4A*-KO, *siNFAT5, siCREB5*), whereas *siPPARA* and *siHIVEP2* shifted the scalar logit in the opposite direction despite strong 30D alignment. This divergence indicates that the high 30D cosine similarity for *siPPARA* and *siHIVEP2* is carried predominantly by components of the shifts projected onto the subspace orthogonal to the 1D failed-repair axis *w*, showing that whole-embedding cosine similarity does not guarantee directional alignment along a specific target readout; shared controls, differing assay contexts, and the small sample of five factors further limit causal interpretation. As a model-derived internal consistency check, projecting the optimal 3-TF control vector back to gene space via inverse PCA shifted all 10 canonical PT and failed-repair markers present in the 799-gene intersection in the expected direction (*LRP2* +0.47, *SLC34A1* +0.39, *HNF4A* +0.29, *ALDOB* +0.03; *VCAM1* −0.57, *TPM1* −0.41, *HAVCR1* −0.40, *CCL2* −0.23, *SOX9* −0.19, *PROM1* −0.05 SD; *CUBN* and *SLC5A2* absent; Figure 6D).

## 3 Discussion

Our results demonstrate that computational estimates of cellular reachability, prioritized TF targets, and model-inferred early- versus late-stage capacity in epithelial repair are strongly shaped by population composition, cohort sampling, and mathematical representation. Our closed-form covariance decomposition explains this behavior: substituting pure healthy and injured population moments into *B*_pred_(*p*) = Σ_*ZX*_ (*p*)[Σ_*XX*_ (*p*) + *λ*(*p*)*I*]^*−*1^ reproduces within-population empirical reachability curves across mouse kidney (*R*^2^ = 0.9625), KPMP human biopsies (*R*^2^ = 0.922–0.944), Wilson et al. snRNA-seq [9] (*R*^2^ = 0.960), and a separately trained human lung fibrosis model (Natri et al. [32]; 30-split 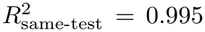 for KRT5^*−*^KRT17^+^ and 0.991 for *Transitional AT2*). Decomposing the pooled ridge estimator across both organs establishes the mechanism: varying ridge regularization *λ*(*p*) contributes negligibly, whereas the between-state mean-shift outer product *p*(1−*p*)Δ*μ*Δ*μ*^*⊤*^ accounted for most observed capacity inflation and contributed substantially to rank reordering, while within-state covariance reweighting (1−*p*)Σ_*H*_ + *p*Σ_*I*_ drives baseline attenuation. Across held-out donors, training-donor moments preserved distortion curve shape in both kidney (*r* = 0.84–0.91, rising to 0.94–0.98 excluding *p* = 1 in our separate Stage 24 replication) and lung (*r* = 0.97–0.99), while predictive *R*^2^ for the capacity ratio proved sensitive to donor concentration and resampling scheme (including under the Vanderbilt-only full refit). Our 40-setting independent-reference donor-split benchmark in KPMP (with donor-disjoint downstream estimation and TF standardization, conditional on the fixed 799-gene representation) (decoupling *n*_*I*_ from reference pool size *n*_*H*_) delineates an objective-dependent trade-off: focal-only estimation achieved higher mean top-3 overlap than pooling in all 8*/*8 settings at *n*_*I*_ = 500 (nominal split-conditional *p* ≤ 0.0044 across all six *n*_*H*_ ≥ 500 settings, three surviving 40-test Holm adjustment), whereas pooled estimation retained higher mean full-18-TF Spearman correlation and fewer mean sign disagreements across all 40*/*40 settings; an *H*-only baseline further showed that differentiated PT alone already shares high top-3 overlap with aPT (reaching *J* = 0.883 at (500, 2,000) vs. focal-only 0.800), whereas in non-aPT focal-only at *n*_*I*_ = 500 exceeded both pooling and *H*-only. The preferred estimator therefore depends explicitly on whether the analyst prioritizes top-3 focal target recovery at sufficient injured-cell counts or full-panel rank stability under scarcity. Donor-level bootstrapping further demonstrated substantial attenuation of the negative *ESRRG* gain under pooling, although the sign of the pooled estimate remained uncertain (95% CI [−0.040, +0.051]), while *FOS* and *EGR1* exhibited greater sensitivity to sampling variability. Conceptually, zeroing Δ*μ* in Proposition 2 is the multivariate regression analogue of conditioning on cell state to prevent Simpson’s-paradox confounding, where between-state mean differences distort or invert within-state slopes. Although single-cell controllability and reprogramming pipelines routinely fit a single global operator *B* across mixed tissue to maximize sample size, our decomposition demonstrates that such pooling conflates state abundance with within-state score associations; nonlinear GRN and deep perturbation architectures trained on unstratified cohorts face an analogous composition-confounding risk whenever latent representations encode both state identity and within-state dynamics.

Auditing donor-level scores against cell-type composition clarifies what whole-biopsy summaries measure. Although frozen murine *L*_2_-PCA separated human aPT from differentiated PT-S1/S2/S3 in KPMP (AUC = 0.907; no-TF PCA 0.884) and PT_VCAM1_ from PT in Wilson et al. [9] (AUC = 0.940; mouse-only HVG AUC = 0.942), repeated 5-fold cross-validation (*M*_1_ vs. *M*_2_ vs. *M*_3_) showed that injured-cell fraction (*f*_aPT_) matched or exceeded whole-donor score discrimination. Within injured or homeostatic epithelial compartments, chronic disease cohorts showed elevated cross-sectional scores relative to strict controls in KPMP CKD (within-aPT AUC = 0.758, *p* = 0.010; 0.643 vs. All Reference), Wilson DKD (within-PT_VCAM1_ AUC = 0.900, *p* = 0.030), and Natri IPF (within-*AT2* AUC = 0.887, persisting at 0.833 under the Vanderbilt-only full refit and 0.888–0.893 under separated TF/transitional PCA exclusions), whereas KPMP AKI showed no clear difference from strict controls (AUC = 0.494, CI 0.273–0.727) and a non-significant direct contrast against CKD (AUC = 0.651, *p* = 0.083). Longitudinal sampling will be required to test whether these cross-sectional differences reflect progressive within-cell remodeling.

The negative result in Kuppe et al. [6] defines a practical boundary condition. When the exact same frozen snRNA-seq mouse models were applied to FACS-sorted CD10^+^ whole-cell scRNA-seq, cross-species discrimination collapsed (AUC = 0.387–0.468), cluster mean logits compressed tightly to 2.67–3.11, and the mixture curve flattened (MAE = 0.043–0.077). Because Kuppe et al. differs from Wilson et al. simultaneously in CD10^+^ enrichment, single-cell versus single-nucleus chemistry, label definitions, and case mix, the specific cause of lower transfer cannot be isolated from these two cohorts; together, they show that frozen cross-species representations should be audited before deployment across distinct assay protocols.

Auditing all five human single-TF perturbations from the Humphreys laboratory without post-selection supports exploratory cross-species 30D alignment (assay-respecting within-RPTEC 4! assignment test *p* = 1*/*24 = 0.0417; unrestricted 5! across both assays *p* = 0.0083) while highlighting sensitivity to shared in vitro variation [28]: on the common raw target, uncentered model predictions average +0.579 versus +0.052 for a strict leave-one-out shared mean-shift baseline (with mean-centered residual alignment at +0.644), yet scalar FR-logit signs still diverge from 30D alignment for *siPPARA* and *siHIVEP2* —echoing recent benchmarking efforts for virtual cell perturbation models showing that no single transcriptomic similarity metric captures biological validity across cellular contexts [34, 35]. Extending this audit to two-stage murine Sinkhorn Optimal Transport dynamics (Supplementary Note S1 and Supplementary Figure S1) reinforces the same methodological boundary: restricting the Day 14 operator *B*_d14_ from pooled tissue to injured-only *NewPT2* nuclei halves inferred late capacity (19.75→9.38 in *z*-PCA), directly echoing Equations 2–4, while separating geometric Mahalanobis proximity (590*/*600 nuclei moving closer to Healthy PT) from linear hyperplane crossing (13*/*596). Moreover, grouped 3-fold animal-cohort evaluation (*n* = 3 mice per timepoint) confirms that complex transition models do not reliably beat simple linear or mean-shift baselines at low biological sample size. Moreover, as recent spatial and mechanistic studies emphasize [11, 12], persistent failed-repair epithelium is reinforced by cell-extrinsic fibroinflammatory niches—including myofibroblasts, scar-associated macrophages, and B-cell-rich tertiary lymphoid tissues—indicating that eliminating composition bias from cell-intrinsic TF regressions is a necessary methodological safeguard rather than a complete description of tissue-level repair.

### Limitations of the study

Eight boundaries frame these conclusions. First, all state operators *B* are estimated from observational transcriptomic associations and cannot establish causal regulatory mechanisms without interventional data. Second, TF mRNA expression does not equate to functional TF protein activity, nuclear localization, posttranslational modification, or chromatin accessibility, particularly for inducible pathways such as NF-*κ*B and AP-1. Third, because individual cells were not longitudinally tracked across timepoints, Optimal Transport maps represent inferred population-level correspondences and exhibit barycentric variance contraction rather than true single-cell lineages. Fourth, longitudinal murine cohorts have modest biological animal counts (*n* = 3 biological mice per timepoint in GSE139107 after collapsing technical libraries; *n* = 2 per group/timepoint in GSE197626), limiting statistical power for animal-level LOAO transition modeling. Fifth, both human perturbation datasets (GSE226439 and GSE220222) originate from the same laboratory (Humphreys lab) and project bulk RNA-seq onto a single-nucleus PCA space, introducing platform and amplitude mismatches. Sixth, directional reachability and Gramian spectra are strictly properties of the fitted linear operator and standardized model-imposed bounds, and decreasing Mahalanobis distance does not by itself prove on-manifold physiological restoration or account for cell-extrinsic fibroinflammatory niche reinforcement [11, 12]. Seventh, although the 1,005-gene Mouse-HVG + 18-TF model replicated cell discrimination in Wilson et al. [9] snRNA-seq (AUC = 0.942) and a separate non-Humphreys human lung model (Natri et al. [32], including the Vanderbilt-only full refit) showed parallel composition sensitivity, Wilson et al. also originated from the Humphreys laboratory whereas Kuppe et al. [6] used FACS-sorted CD10^+^ scRNA-seq; validation on an unsorted, non-Humphreys human kidney snRNA-seq biopsy cohort therefore remains a priority. Eighth, our analysis evaluates transcriptional shifts without functional verification of restored solute transport or reduced interstitial fibrosis.

## 4 Methods

Key resources, dataset provenance, eight-configuration lung sensitivity audits, split-hygiene specifications, and independent-donor/mechanism audits are provided in Electronic Supplementary Material, Tables S1–S6.

### 4.1 Dataset acquisition and preprocessing

Six single-cell/single-nucleus epithelial datasets and two bulk human perturbation studies (seven resource groups) were analyzed: (i) murine longitudinal bilateral IRI snRNA-seq (NCBI GEO: GSE139107 [4]; 50,175 proximal tubule nuclei across Control, 4 h, 12 h, Day 2, Day 14, and Week 6); (ii) human clinical kidney biopsy snRNA-seq from the Kidney Precision Medicine Project (KPMP [10]; 87,599 proximal tubule nuclei across 79 donors); (iii) external human diabetic kidney disease cortex snRNA-seq (Wilson et al. [9], CZ CELLxGENE collection `b3e2c6e3-9b05-4da9-8f42-da38a664b45b;` 11,478 PT nuclei across 11 donors: 5 DKD vs. 6 normal/control); (iv) external European FACS-sorted CD10^+^ human PT scRNA-seq (Kuppe et al. [6], Zenodo record `4059315, Human_CD10plus;` 31,875 PT cells across 8 donors with official clinical status from `KidneyMap/patient_disease.txt:` 3 CKD [`CDp1,2,7`] vs. 5 healthy [`CDp3,4,5,6,8]`); (v) cross-organ human lung fibrosis scRNA-seq (Natri et al. [32], GSE227136, CZ CELLxGENE collection `07e12576-b41b-4350-adfc-059bfc4328ea;` 471,905 total lung cells sliced via memory-safe `backed=“r”` mode to 49,808 alveolar epithelial cells across 118 donors: 52 Control, 38 IPF, 28 other ILD); (vi) external murine surgical IRI scRNA-seq contrasting repair-biased IRI/CL-NX and atrophy-biased U-IRI (GSE197626 [13]; 49,958 PT cells across 14 mice); and (vii) five bulk RNA-seq human single-TF perturbation experiments from two studies by the Humphreys laboratory: 3D kidney organoid *HNF4A*-KO (GSE226439 [33], *n* = 6 vs. 6) and 2D primary human RPTEC knockdowns *siPPARA, siHIVEP2, siNFAT5*, and *siCREB5* (GSE220222 [14], *n* = 3 vs. 3 per condition). Single-nucleus and single-cell `.h5ad` matrices were loaded via `anndata;` raw UMI counts in Kuppe et al. (`.mtx`) were library-size normalized to log(1 + CP10K), while pre-log-normalized Wilson et al. (max = 6.9) and Natri et al. (max = 4.18) profiles were used directly.

### 4.2 Sample inclusion, biological grouping, and feature-set controls

All 87,599 author-annotated PT nuclei across all 79 KPMP donors were retained without donor exclusion, audited into Strict Healthy Reference (*n* = 11), Subclinical Reference (*n* = 13: 6 tumor nephrectomy, 4 healthy stone donors, 3 deceased donors), AKI (*n* = 16), and CKD (*n* = 39). Both Strict Healthy Reference (*n* = 11) and All Reference (*n* = 24) control definitions are reported throughout. In GSE139107, auditing the `Replicates` metadata (`1_1, 1_2, 2_1, 2_2, 3` at Day `2; 1_1, 1_2, 2, 3` at Day 14) grouped technical libraries by animal-replicate prefix within each terminal sampling timepoint (*n* = 3 biological animals per timepoint). In Wilson et al. (*n* = 11), Kuppe et al. (*n* = 8), and Natri et al. (*n* = 118, donor summaries requiring ≥ 20 alveolar cells, *n* = 101; Vanderbilt-only refit *n* = 72, *n* = 61 with ≥ 20 cells), all donor-level tests and out-of-donor splits grouped cells strictly by unique donor identifier.

Murine and KPMP expression matrices were harmonized by case-insensitive exact gene-symbol intersection (799 shared genes, 18 conserved TFs: *HNF4A, PPARA, ESRRG, GATA3, NFAT5, CREB5, NFKB1, RELB, KLF6, GLIS3, HIVEP2, RREB1, SOX9, SOX4, FOS, STAT3, SMAD3, EGR1*). Three feature-hygiene controls were evaluated: (i) a strict 781-gene non-TF PCA in kidney excluding all 18 candidate TFs from PCA construction; (ii) a Mouse-Only HVG gene set (top 1,000 highest-variance genes in GSE139107 plus the 18 TFs, 1,005 genes total) applied externally to Wilson et al. (896*/*1,005 present) and Kuppe et al. (837*/*1,005 present); and (iii) in Natri et al. lung, train-only top 1,000 HVGs paired with 18 alveolar/aberrant-basaloid TFs (*NKX2-1, FOXA2, CEBPA, ETV5, KLF5, GATA6, TP63, SOX9, SOX4, KLF6, HMGA2, SMAD3, NFKB1, STAT3, ATF3, FOS, JUN, EGR1*), tested separately under TF-only exclusion, transitional-cell-only exclusion, joint exclusion, and the Vanderbilt-only full refit (within-source sensitivity).

### 4.3 Failed-repair score, reference projection, and linear operator estimation

Each cell’s 799-gene log-expression vector *x*_*i*_ ∈ ℝ^799^ was approximately unit-normalized via 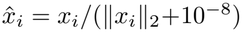, centered strictly using the frozen murine reference mean *μ*_ref_, and projected onto the top *d* = 30 principal components *V*_30_ ∈ ℝ^799*×*30^ fitted exclusively on GSE139107, giving 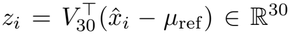. A balanced *L*_2_-regularized logistic classifier (`scikit-learn`, *C* = 1.0, `class_weight=“balanced”`) separating Healthy Control PT (*PTS1/S2/S3*) from persistent failed-repair PT (*NewPT2*) defined *ℓ*(*z*) = *w*^*⊤*^*z* + *b*. Within-species murine generalization was benchmarked via leave-one-biological-animal-out (LOAO) cross-validation across all 18 biological mice (and 3-fold replicate-ID CV), refitting *μ*_ref_, 30D *L*_2_-PCA, and logistic weights inside each training fold to evaluate out-of-fold cell-level discrimination and descriptive animal-by-state mean logit separation (Supplementary Table S4). Clinical models *M*_1_ (*f*_aPT_), 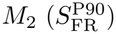, and *M*_3_ 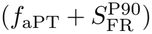 were compared by 20-repeat stratified 5-fold CV and 10,000-iteration paired donor bootstrap. Within a specified cell population of size *N*, letting 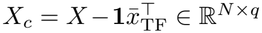 (*q* = 18 standardized TFs) and 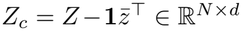 denote column-centered matrices with sample covariances 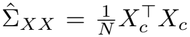 and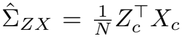, the linear operator *B* ∈ ℝ^*d×q*^ was estimated by centered Ridge regression 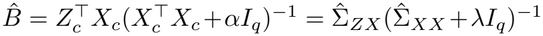, with *α* = *Nλ* and 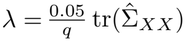 in composition sweeps (and *α* = 10.0 in dynamic transition regressions). Covariance-aware geometric proximity was quantified via regularized Mahalanobis distance 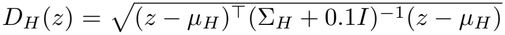 relative to Healthy Control PT (*μ*_*H*_, Σ_*H*_).

### 4.4 Analytical derivations (Propositions 1 and 2)

In the primary specification used across Figures 2–3 and Supplementary Table S6, the *q* = 18 candidate TF predictor matrix *X* is extracted prior to row-wise *L*_2_ normalization of the 799-gene state vector (with post-*L*_2_ TF extraction audited in parallel as a labeled sensitivity in Supplementary Table S6B). Under mean-centering of *X* and *Z*, the ridge gain 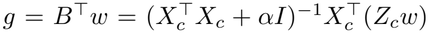 is algebraically equivalent to scalar ridge regression directly onto the failed-repair score *Z*_*c*_*w*.

#### Proposition 1

(Exact Sparse Bounded Directional Reachability). *Let z*^*′*^ = *z* + *Bu (B* ∈ ℝ^*d×q*^*), ℓ*(*z*) = *w*^*⊤*^*z* + *b*, ∥*u*∥_0_ ≤ *k (*1 ≤ *k* ≤ *q, with u*_max_ *>* 0 *and positive local capacity C*_max_(*k*, 1) *>* 0 *for normalized ratios), and* ∥*u*∥_*∞*_ ≤ *u*_max_. *With g* = *B*^*⊤*^*w and sorted magnitudes* |*g*|_(1)_ ≥ · · · ≥ |*g*|_(*q*)_, *the maximum score reduction is* 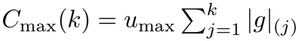, *and ℓ*(*z*^*′*^) ≤ 0 *is attainable from ℓ*(*z*) *>* 0 *if and only if ℓ*(*z*) ≤ *C*_max_(*k*).

*Proof*. Because *ℓ*(*z* + *Bu*)−*ℓ*(*z*) = *g*^*⊤*^*u*, maximizing −*g*^*⊤*^*u* over ∥*u*∥_0_ ≤ *k*, ∥*u*∥_*∞*_ ≤ *u*_max_ selects the *k* largest entries of |*g*| with 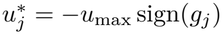 [36], giving min_*u*_ *ℓ*(*z* + *Bu*) = *ℓ*(*z*)−*C*_max_(*k*).

#### Proposition 2

(Rank-One Mixture Gain Decomposition). *Under the mixture covariances in Equations 2–3, define the within-state regularized covariance A*(*p*) = (1−*p*)Σ_*XX,H*_ + *p*Σ_*XX,I*_ + *λ*(*p*)*I*_*q*_ ≻ 0, *within-state cross-covariance*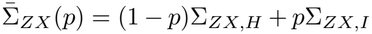, *state-centered operator* 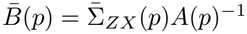, *and state-centered gain* 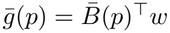. *Then the pooled Ridge gain vector g*_pred_(*p*) = *B*_pred_(*p*)^*⊤*^*w decomposes exactly as*

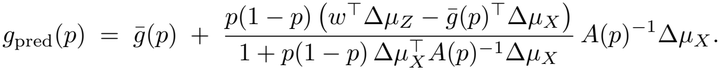

*Proof*. Write *γ* = *p*(1−*p*), *v*(*p*) = *A*(*p*)^*−*1^Δ*μ*_*X*_, and 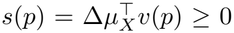. Applying the Sherman–Morrison identity to 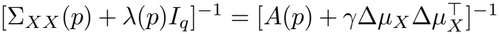 yields 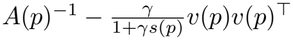. Multiplying on the left by 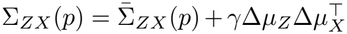 and simplifying gives 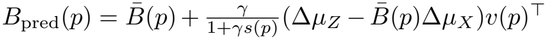. Transposing and multiplying by *w* yields the stated identity.

### 4.5 Composition sweeps, mechanism decomposition, sample-size controls, and donor splits

Equal-size pools (*N* = 1,000, 10 seeds) were sampled across *p* ∈ {0.025, 0.10, 0.25, 0.50, 0.75, 1.00} in Mouse GSE139107, Human KPMP, Wilson et al., Kuppe et al., and Natri et al. (30 stratified 50/50 donor splits). Mechanism decomposition compared three analytical curves: full pooled with varying *λ*(*p*), pooled with fixed *λ*_ref_ = 0.05 tr(Σ_*XX,I*_)*/q*, and state-centered (setting Δ*μ*_*X*_ = 0, Δ*μ*_*Z*_ = 0) with fixed *λ*_ref_. Sample-size-matched controls compared pooled mixtures (*N−n*_*I*_ healthy + *n*_*I*_ injured) against pure injured subsamples (*n*_*I*_ = *Np* injured cells alone) using identical top-3 Jaccard and sign-flip metrics relative to full focal-state local gains. In KPMP, a 500-iteration donor-level bootstrap computed 95% CIs for *g*_*j*_(1), *g*_*j*_(2.5%), and sign-flip probabilities across all 18 TFs. Out-of-donor evaluation in KPMP (30 random 50/50 splits, 5-seed empirical sweeps in Figure 2D) and lung (30 stratified 50/50 splits) reported Pearson *r*, MAE (benchmarked against a flat ratio of 1), and *R*^2^, with endpoint-excluded (*p <* 1) KPMP evaluation reported from the separate 30-split donor-disjoint replication using training-only TF standardization (Stage 24 Audit C; Supplementary Table S6C; 5 empirical draws per split and fraction). In Stage 24 Audit A (Supplementary Table S6A), paired two-sided Wilcoxon signed-rank tests removed zero differences prior to SciPy’s automatic method selection (`zero_method=‘wilcox’`) with 40-test Holm adjustment. All donor-split downstream estimation, TF standardization, and reference comparisons were performed using disjoint donor partitions, conditional on the fixed 799-gene representation. Algorithm 1 summarizes the end-to-end projection, covariance-decomposition, and reachability audit pipeline.

### 4.6 Human perturbations, Optimal Transport, and animal-cohort evaluation

Raw bulk count matrices from GSE226439 and GSE220222 (`sample.*` columns) were normalized to log_2_(CPM+1), averaged by condition prior to row-wise *L*_2_ normalization on the 799 shared symbols, and projected onto the frozen 30D mouse *L*_2_-PCA space. Empirical shifts 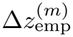 were compared by 30D cosine similarity against −2*B*_mouse_*e*_*m*_, alongside exact 5! = 120 and exploratory within-RPTEC 4! = 24 permutations, 1,000-iteration full-column Monte Carlo permutations, full-set Systema centering [28], and strict leave-one-perturbation-out (LOO) centering where the mean shift 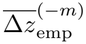 and predicted mean shift 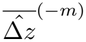 exclude contrast *m*.

Population-level Day 2→Day 14 correspondences in GSE139107 were inferred via entropic Sinkhorn OT [37, 38, 39] (80 iterations, *ε* = 0.15 median(*C*)), fitting affine transitions *z*_*t*+1_ = *A*_2_*z*_*t*_ + *b*_2_ by Ridge regression (*α* = 10) in a controlled 2 × 2 design (Whole-Tissue vs. Injured-Only × *z*-PCA vs. *L*_2_-PCA), recording newly crossing initially positive nuclei (*ℓ*_0_ *>* 0→*ℓ*_1_ ≤ 0), a 24-cell budget sweep (*k* ∈ {2, 3, 6}, *u*_max_ ∈ {1, 2}), and the Shannon effective rank [40] of the two-stage Gramian 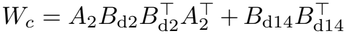 [18]. Grouped 3-split animal-cohort evaluation held out one Day 2 and one Day 14 replicate block per fold, refitting scaling, PCA, FR axis, and Sinkhorn OT inside training folds before benchmarking Linear Ridge, 2-layer MLP (`early_stopping=True`), RBF Kernel Ridge, Mean-Shift, and Identity by held-out *W*_1_ and barycenter *R*^2^.

#### Algorithm 1

Composition-Sensitivity, Gain Decomposition, and Sparse Reachability Audit

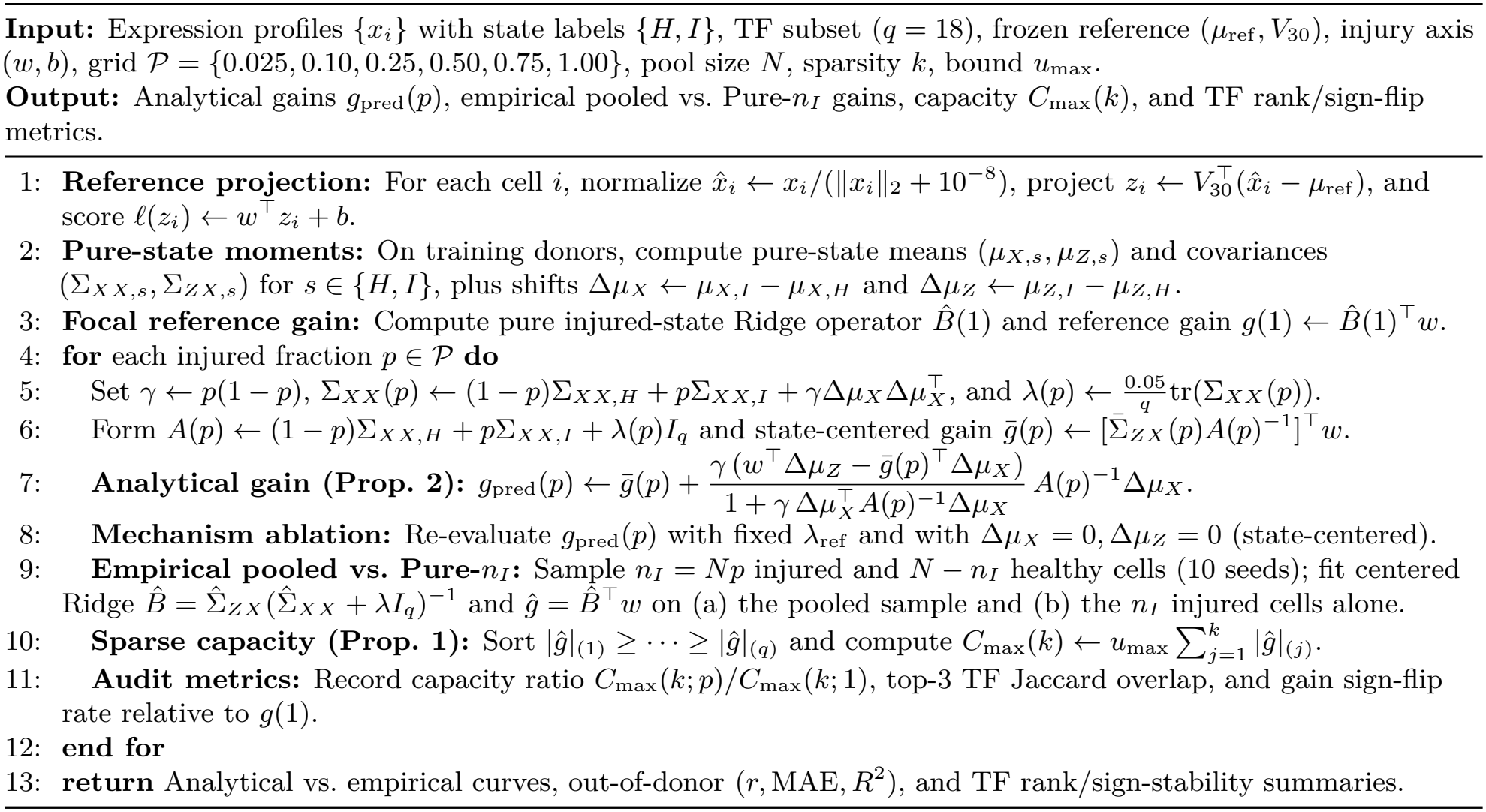

### 4.7 Reproducibility and software environment

All outputs were generated deterministically (global seed 42; 10,000-iteration donor bootstraps in Table S5 and Figure 3D executed sequentially from a shared RNG stream) via eight unified Python scripts: `stage14_18_unified_audit.py` (Python 3.13.18, `anndata` 0.14.0, `numpy` 2.5.5, `scipy` 1.18.1, `pandas` 2.3.3, `scikit-learn` 1.10.0), stage19_external_human_validation.py, stage20_v9_lung_complete_audit.py (anndata 0.13.5, numpy 2.1.3, scipy 1.16.3, scikit-learn 1.6.1), stage21_kidney_reviewer_ablations.py, stage21_lung_reviewer_ablations.py, stage22_mouse_loao_classifier_cv.py, stage24_unified_clean_audit.py (superseding Stage 23 with dual pre-/post-*L*_2_ reconciliation and donor-disjoint split scaling), and `stage25_v18_provenance_audit.py` (exporting per-animal mouse LOAO inventories and verified sample.* LOO-Systema provenance tables).

All figures were rendered programmatically from verified `.csv` and `.npy` outputs using relative-path scripts bundled in the release archive.

## Supporting information

Electronic Supplementary Material

## Ethics

This study performed secondary computational analysis exclusively on publicly available, de-identified human and murine transcriptomic datasets; no new human tissue collection, animal experimentation, or institutional ethics approval was required.

## Data Accessibility

All datasets are publicly available via the KPMP Atlas, CZ CELLxGENE (Wilson et al. 2022, collection `b3e2c6e3-9b05-4da9-8f42-da38a664b45b;` Natri et al. 2024, collection `07e12576-b41b-4350-adfc-059bfc4328ea`), Zenodo (Kuppe et al. 2021, record 4059315), and NCBI GEO (GSE139107, GSE197626, GSE226439, GSE220222, GSE227136). All reproducible notebooks, unified audit and ablation scripts (stage14_18_unified_audit.py, stage19_external_human_validation.py, stage20_v9_lung_complete_audit.py, stage21_kidney_reviewer_ablations.py, stage21_lung_reviewer_ablations.py, stage22_mouse_loao_classifier_cv.py, stage24_unified_clean_audit.py, stage25_v18_provenance_audit.py), verified outputs, and figure-generation code are openly available at https://github.com/fatemeh12nazari20/kidney-pt-failed-repair-control.

## Declaration of AI Use

Google Gemini was used as an assistive tool for English language editing, LaTeX typesetting, and formatting; all study design, analyses, verification, and interpretation were performed and approved by the authors, who take full responsibility for the manuscript.

## Authors’ Contributions

F.N.: conceptualization, data curation, formal analysis, investigation, methodology, software, validation, visualization, writing—original draft, writing—review and editing. V.A.: methodology, formal analysis, validation, writing—review and editing. Z.J.: conceptualization, supervision, validation, writing—review and editing. All authors gave final approval for publication and agreed to be held accountable for the work performed therein.

## Acknowledgements

We thank the Kidney Precision Medicine Project (KPMP) consortium and the authors of GSE139107, GSE197626, GSE226439, GSE220222, Wilson et al. (2022), Kuppe et al. (2021), and Natri et al. (2024) for making their datasets publicly accessible. Schematic icons in Figures 1A and 6A were adapted from Servier Medical Art (https://smart.servier.com/, CC BY 4.0) and Bioicons (https://bioicons.com/, CC0).

