## Supplementary material for "How Cell-State Composition Reshapes Transcription Factor Rankings and Inferred Reachability in Kidney and Lung Epithelia": Electronic Supplementary Material

[*]Corresponding authors: zahra.jafari85321@gmail.com (Z.J.); fatemeh.nazari.a@gmail.com (F.N.)


#### Supplementary Table S1: Key Resources and Model Provenance

| Module / Dataset | Model Configuration & Provenance | Reproducible Output |
| --- | --- | --- |
| Mouse LOAO CV & KPMP Clinical Models (Figs. 1, 3; Tables S4–S5) | 18 biological mice (LOAO + 3-fold CV); 87,599 KPMP PT (79 donors), 799 symbols (+ 781 non-TF control), 18 TFs, per-cell $L_2$ + frozen 30D mouse PCA; 10,000-iter boot; 20×5-fold CV ($M_1/M_2/M_3$) | GSE139107 (Kirita et al., 2020), KPMP (Lake et al., 2023); `donor_stats_verified.csv`, `donor_composition_m1_m2_m3.csv`, `animal_level_results.csv`; Kaggle-generated: `stage22_mouse_loao_cv_summary.csv`, `stage22_mouse_loao_per_animal.csv`, `stage22_mouse_animal_inventory.csv`, `q4_kidney_no_tf_pca.csv` |
| Composition Theory, Decomposition & Instability (Figs. 2, 3) | 799 symbols, 18 TFs, $N = 1{,}000$, 10 seeds, fixed global SD, $\lambda(p)$ vs. fixed $\lambda_{\mathrm{ref}}$ vs. state-centered, pure-$n_I$ control, 30 KPMP splits (with/without $p = 1$), 500-iter donor boot | GSE139107 (Kirita et al., 2020), KPMP (Lake et al., 2023); `composition_analytical_vs_empirical.csv`, `out_of_donor_analytical_generalization.csv`, `target_ranking_instability.csv`; Kaggle-generated: `q1_mechanism_decomposition.csv`, `q2_sample_size_control.csv`, `q2_kpmp_donor_bootstrap_gains.csv` |
| External Human Kidney Validation (Fig. 4) | Wilson 2022 snRNA-seq (11,478 PT, 11 donors; CZ CELLxGENE) & Kuppe 2021 $CD10^+$ scRNA-seq (31,875 PT, 8 donors; Zenodo 4059315); 799-gene + Mouse-Only HVG (1,005 genes) | Wilson (Wilson et al., 2022), Kuppe (Kuppe et al., 2021); `wilson_donor_results.csv`, `stage19_summary.json`, `external_human_mixture_law.csv`, `external_human_target_ranking_instability.csv` |
| Human Lung Framework Audit (Fig. 5) | Natri 2024 lung scRNA-seq (49,808 alveolar cells, 118 donors; GSE227136 / CZ CELLxGENE); 18 lung TFs; 30×50/50 OOD + 5-fold OOF + mechanism decomposition + sample-size control + separated PCA exclusions + Vanderbilt full refit | Natri (Natri et al., 2024); `stage20_v9/primary/{curves,donors,metrics}.csv`; Kaggle-generated sensitivity tables via `stage20_v9_lung_complete_audit.py` & `stage21_lung_reviewer_ablations.py` |
| Human Perturbations (Fig. 6) | All 5 assays from Humphreys lab (`sample.*` cols only), frozen 30D mouse $L_2$-PCA, exact $5! = 120$, within-RPTEC $4! = 24$, 1,000-MC null, strict LOO-Systema | GSE226439 (Yoshimura et al., 2023), GSE220222 (Ledru et al., 2024); `perturbation_all_five.csv`, `perturbation_permutation_summary.csv`, `permutation_null.npy`; Kaggle-generated via `stage25_v18_provenance_audit.py`: `q5_loo_systema.csv`, `q5_perturbation_30d_vectors.csv` |
| $2 \times 2$ OT, Budgets & Animal-Cohort CV (Note S1, Fig. S1) | Same 799 symbols, 18 TFs, Sinkhorn OT (80 iter, $\varepsilon = 0.15\,\mathrm{med}(C)$), 24-budget sweep, $\ell_0 > 0$ crossing, grouped 3-split animal-cohort CV | GSE139107 (Kirita et al., 2020); `dynamic_2x2_controlled_audit.csv`, `mahalanobis_healthy_distance.csv`, `loao_leakage_free_ot_cv.csv`; Kaggle-generated: `q6_ot_newly_crossing_and_24budget.csv` |
| External Mouse (Text) | 49,958 PT (14 mice), 2,747 shared symbols, separate cohort $z$-scoring (reported distinctly from $L_2$ model) | GSE197626 (Xu et al., 2022); `model_configuration.json` |
| Stage 24 Unified Leakage-Free Audit (Table S6) | Dual pre-/post-$L_2$ Proposition 2 reconciliation (Eq. 4 verified $< 10^{-10}$); strictly leakage-free 40-setting KPMP donor-split benchmark (+ $H$-only baseline & Holm $p$); 150-row analytical & separate 30-split empirical replication of the Figure 2D design (log-ratio MSE + oracle $R^2$) | KPMP (Lake et al., 2023), GSE139107; `stage24_unified_clean_audit.py`, `auditA/B/C_*.csv` |

#### Supplementary Table S2: Human Lung Predictive $R^2$ and Source-Blocked Sensitivity Audit

| Run | Cell-wt KRT17 $R^2$ | Cell-wt Trans. $R^2$ | Donor-wt KRT17 $R^2$ | Donor-wt Trans. $R^2$ | OOF Within-AT2 AUC |
|---|---|---|---|---|---|
| Primary (all 118 donors) | −6.911 | +0.547 | −0.216 | −1.664 | 0.887 |
| Omit TFs from PCA only | −7.752 | +0.484 | −0.377 | −1.850 | 0.888 |
| Omit Trans. from PCA only | −5.117 | +0.524 | −0.059 | −2.093 | 0.892 |
| Joint restriction (no TF/Trans.) | −5.704 | +0.501 | −0.162 | −2.117 | 0.893 |
| Vanderbilt-only full refit ($n = 72$) | −11.881 | +0.526 | −6.311 | −2.859 | 0.833 |
| Omit `VUHD117` (exploratory) | +0.519 | +0.452 | −0.289 | −1.830 | 0.937 |
| Omit `VUILD108` (exploratory) | −11.460 | +0.763 | −1.251 | −0.539 | 0.888 |
| Omit both (exploratory) | +0.685 | +0.703 | −1.328 | −0.492 | 0.936 |

Mean train-to-test $R^2$ across 30 overlapping donor splits and 5-fold OOF within-*AT2* IPF vs. Control AUC ($n_{\mathrm{epi}} \geq 20$). Donor resampling modifies test sampling and its local reference denominator only; training moments remain cell-weighted. Exact mean pooled-vs.-local top-3 Jaccard (`local_rank_jaccard`) across $p \in \{2.5\%, 10\%, 25\%, 50\%, 75\%, 100\%\}$ in the primary cell-weighted run is $0.206, 0.217, 0.355, 0.488, 0.491, 0.838$ for *KRT17* and $0.391, 0.356, 0.363, 0.385, 0.466, 0.768$ for *Transitional AT2* (joint restriction at $p = 2.5\%$: *KRT17* Jaccard 0.225, 12 TFs with nonzero sign-flip rate up to 0.63).

#### Supplementary Table S3: Split-Hygiene and Leakage-Control Audit Across Experimental Modules

| Analysis Module | Grouping Unit | Fitted Strictly on Train / Reference | Held-Out / External Evaluation |
|---|---|---|---|
| Mouse 799-Gene LOAO CV | Biological Animal ($n = 18$) | In-fold $\mu_{\mathrm{ref}}$, 30D $L_2$-PCA, balanced $L_2$-logistic | Held-out biological mouse Control vs. *NewPT2* (Table S4) |
| KPMP Out-of-Sample Scoring | Donor ($n = 79$) | Mouse GSE139107 $\mu_{\mathrm{ref}}, V_{30}, w, b$ (plus 781 non-TF PCA) | All 87,599 KPMP PT nuclei; zero target-cohort stats at inference |
| External Kidney Validation | Donor ($n = 11, 8$) | Frozen 799-gene and Mouse-Only 1,005-gene HVG $L_2$-PCA + classifier | Wilson 2022 snRNA-seq & Kuppe 2021 $\mathrm{CD10}^+$ scRNA-seq |
| KPMP 30-Split OOD Mixture & Audit C | Donor (50/50) | TF SDs & pure moments $(\mu_H, \Sigma_H, \mu_I, \Sigma_I)$ strictly on 39 training donors (conditional on fixed 799-gene panel) | Analytical & separate 30-split empirical sweeps on 40 unseen test donors (Table S6C) |
| KPMP Independent-Ref. Benchmark (Audit A) | Donor (50/50) | TF SDs strictly on 40 estimation donors (conditional on fixed 799-gene panel); focal/pooled/$H$-only draws | Disjoint estimated aPT ranking on 39 held-out reference donors (Table S6A) |
| Lung 30-Split & 5-Fold OOF | Donor (stratified; + Vanderbilt-only) | Sparse train-only HVGs (1,000), $L_2$-PCA, logistic axis, TF SDs, moments | Held-out test donors (cell- & donor-weighted) and OOF donor AUCs |
| Human Perturbation LOO-Systema | Perturbation ($m = 1..5$) | Frozen mouse $L_2$-PCA, $B_{\mathrm{mouse}}$, and 4-contrast LOO mean shift | Target contrast $m$ cosine vs. LOO mean-shift baseline |
| Mouse Temporal OT CV | Biological Animal ($n = 3$/timepoint) | In-fold scaling, 30D PCA, FR axis, Sinkhorn OT, Ridge/MLP/RBF | Held-out Day 2 & Day 14 animal blocks ($W_1$ and barycenter $R^2$) |

#### Supplementary Table S4: Animal-Level Cross-Validation of the 799-Gene Murine Classifier (GSE139107)

| CV Scheme / PCA Scope | Cell ROC-AUC | Cell PR-AUC | Balanced Acc. | Animal-by-State Sep. |
| --- | --- | --- | --- | --- |
| LOAO ($n = 18$ mice; in-fold PCA on all train nuclei) | 0.9972 | 0.9949 | 0.9838 | 1.0000 |
| LOAO ($n = 18$ mice; in-fold PCA on cls. nuclei only) | 0.9974 | 0.9954 | 0.9853 | 1.0000 |
| LOAO ($n = 18$ mice; fixed full-dataset PCA) | 0.9972 | 0.9949 | 0.9842 | 1.0000 |
| 3-Fold Replicate-ID CV (mean ± SD across folds 1–3) | $0.9971 \pm 0.0022$ | — | $0.9850 \pm 0.0015$ | — |

Exact primary model configuration (799 shared symbols, row-wise $L_2$ normalization, 30D PCA, balanced $L_2$-logistic regression $C = 1.0$) evaluated on 10,793 Control *PTS1/S2/S3* vs. 3,816 *NewPT2* nuclei across 18 biological mice (technical libraries grouped by mouse ID). Out-of-fold animal-by-state mean logits ranged from $-4.72$ to $-3.84$ for Control *PTS1/S2/S3* versus $+0.85$ to $+7.34$ for *NewPT2* ($+6.80$ to $+7.34$ at Day 14; minimum Day 14 vs. Control gap $+10.64$). Because *NewPT2* spans all 18 biological mice—including 54 nuclei across all 3 sham Control mice (3 unique animals in Control *PTS1/S2/S3*, 18 in *NewPT2*, with all 3 Control mice contributing to both states)— the 1.0000 aggregate separation therefore measures descriptive separation of animal-by-state averages rather than a one-score-per-animal diagnostic classifier (per-animal inventory script: `stage25_v18_provenance_audit.py`).

#### Supplementary Table S5: Complete 79-Donor KPMP Bootstrap Confidence Intervals and Mann-Whitney $U$ Tests

| KPMP Clinical Contrast ($n = 79$ Donors) | ROC-AUC | 95% Bootstrap CI | Two-Sided $p$ |
| --- | --- | --- | --- |
| AKI ($n = 16$) vs. Strict Healthy ($n = 11$) — Mean FR | 0.807 | 0.602–0.972 | 0.0083 |
| CKD ($n = 39$) vs. Strict Healthy ($n = 11$) — Mean FR | 0.776 | 0.569–0.942 | 0.0057 |
| AKI ($n = 16$) vs. Strict Healthy ($n = 11$) — P90 ($S_{\text{FR}}^{\text{P90}}$) | 0.847 | 0.659–0.983 | 0.0028 |
| CKD ($n = 39$) vs. Strict Healthy ($n = 11$) — P90 ($S_{\text{FR}}^{\text{P90}}$) | 0.872 | 0.695–0.986 | $2.0 \times 10^{-4}$ |
| All Diseased ($n = 55$) vs. Strict Healthy ($n = 11$) — P90 | 0.864 | 0.689–0.977 | $1.5 \times 10^{-4}$ |
| AKI ($n = 16$) vs. All Reference ($n = 24$) — P90 | 0.701 | 0.526–0.849 | 0.035 |
| CKD ($n = 39$) vs. All Reference ($n = 24$) — P90 | 0.712 | 0.562–0.848 | 0.0052 |
| All Diseased ($n = 55$) vs. All Reference ($n = 24$) — P90 | 0.708 | 0.559–0.842 | 0.0034 |

Computed from the verified 79-donor KPMP table using 10,000-iteration stratified donor bootstrap CIs and two-sided Mann-Whitney $U$ tests verifying $\text{AUC} = U/(n_1 n_0)$.

### Supplementary Table S6: Donor-Disjoint 40-Setting Benchmark, Dual-Pipeline Sign-Flip Reconciliation, and Log-Ratio MSE Audit (Stage 24)

#### Panel A: Complete 40-Setting Independent-Reference Donor-Split Benchmark (KPMP, Primary Pre-$L_2$ TF Specification, 30 Random 50/50 Splits)

| **Comp.** | $n_I$ | $n_H$ | $J_{\text{foc}}$ | $J_{\text{pool}}$ | $J_{H\text{-only}}$ | $\Delta J$ | **Med.** | **W/T/L** | $p_{\text{nom}}$ | $p_{\text{Holm}}$ | $\rho_{\text{f}}/\rho_{\text{p}}$ | **Flips** |
|---|---|---|---|---|---|---|---|---|---|---|---|---|
| *diff. PT* | 25 | 250 | 0.263 | 0.407 | 0.480 | −0.143 | −0.10 | 2/13/15 | 0.023 | 0.418 | 0.27/0.50 | 6.1/2.8 |
| *diff. PT* | 25 | 500 | 0.263 | 0.623 | 0.613 | −0.360 | −0.30 | 1/5/24 | $6.6 \times 10^{-5}$ | 0.0021 | 0.27/0.55 | 6.1/2.9 |
| *diff. PT* | 25 | 1,000 | 0.263 | 0.663 | 0.740 | −0.400 | −0.50 | 2/6/22 | $2.2 \times 10^{-4}$ | 0.0069 | 0.27/0.61 | 6.1/2.5 |
| *diff. PT* | 25 | 2,000 | 0.263 | 0.850 | 0.950 | −0.587 | −0.65 | 1/3/26 | $1.2 \times 10^{-5}$ | $4.4 \times 10^{-4}$ | 0.27/0.70 | 6.1/2.6 |
| *diff. PT* | 50 | 250 | 0.297 | 0.453 | 0.497 | −0.157 | −0.10 | 5/10/15 | 0.013 | 0.267 | 0.24/0.58 | 5.4/2.8 |
| *diff. PT* | 50 | 500 | 0.297 | 0.557 | 0.600 | −0.260 | −0.30 | 1/10/19 | $4.4 \times 10^{-4}$ | 0.012 | 0.24/0.62 | 5.4/2.2 |
| *diff. PT* | 50 | 1,000 | 0.297 | 0.663 | 0.780 | −0.367 | −0.30 | 2/8/20 | $2.6 \times 10^{-4}$ | 0.0075 | 0.24/0.64 | 5.4/1.9 |
| *diff. PT* | 50 | 2,000 | 0.297 | 0.783 | 0.900 | −0.487 | −0.50 | 1/3/26 | $1.7 \times 10^{-5}$ | $6.1 \times 10^{-4}$ | 0.24/0.69 | 5.4/2.4 |
| *diff. PT* | 100 | 250 | 0.447 | 0.463 | 0.433 | −0.017 | 0.00 | 3/20/7 | 0.871 | 1.000 | 0.37/0.66 | 3.9/2.0 |
| *diff. PT* | 100 | 500 | 0.447 | 0.497 | 0.583 | −0.050 | 0.00 | 5/16/9 | 0.563 | 1.000 | 0.37/0.61 | 3.9/2.1 |
| *diff. PT* | 100 | 1,000 | 0.447 | 0.623 | 0.807 | −0.177 | −0.30 | 4/8/18 | 0.037 | 0.634 | 0.37/0.68 | 3.9/1.9 |
| *diff. PT* | 100 | 2,000 | 0.447 | 0.700 | 0.883 | −0.253 | −0.30 | 3/8/19 | 0.0045 | 0.096 | 0.37/0.67 | 3.9/1.9 |
| *diff. PT* | 250 | 250 | 0.597 | 0.637 | 0.523 | −0.040 | 0.00 | 4/21/5 | 0.359 | 1.000 | 0.54/0.73 | 2.7/2.0 |
| *diff. PT* | 250 | 500 | 0.597 | 0.620 | 0.680 | −0.023 | 0.00 | 6/17/7 | 0.703 | 1.000 | 0.54/0.71 | 2.7/1.5 |
| *diff. PT* | 250 | 1,000 | 0.597 | 0.543 | 0.740 | +0.053 | 0.00 | 9/15/6 | 0.413 | 1.000 | 0.54/0.70 | 2.7/1.7 |
| *diff. PT* | 250 | 2,000 | 0.597 | 0.600 | 0.950 | −0.003 | 0.00 | 5/19/6 | 1.000 | 1.000 | 0.54/0.71 | 2.7/1.7 |
| *diff. PT* | 500 | 250 | 0.800 | 0.717 | 0.450 | +0.083 | 0.00 | 8/19/3 | 0.227 | 1.000 | 0.70/0.81 | 2.4/1.9 |
| *diff. PT* | 500 | 500 | 0.800 | 0.607 | 0.677 | +0.193 | 0.00 | 14/14/2 | 0.0041 | 0.095 | 0.70/0.79 | 2.4/1.7 |
| *diff. PT* | 500 | 1,000 | 0.800 | 0.590 | 0.813 | +0.210 | +0.40 | 16/11/3 | 0.0044 | 0.096 | 0.70/0.75 | 2.4/1.6 |
| *diff. PT* | 500 | 2,000 | 0.800 | 0.540 | 0.883 | +0.260 | +0.50 | 17/12/1 | $2.5 \times 10^{-4}$ | 0.0075 | 0.70/0.75 | 2.4/1.5 |
| *non-aPT* | 25 | 250 | 0.133 | 0.547 | 0.530 | −0.413 | −0.40 | 1/0/29 | $2.6 \times 10^{-6}$ | $9.6 \times 10^{-5}$ | 0.24/0.49 | 5.8/2.7 |
| *non-aPT* | 25 | 500 | 0.133 | 0.590 | 0.623 | −0.457 | −0.40 | 0/2/28 | $2.5 \times 10^{-6}$ | $9.6 \times 10^{-5}$ | 0.24/0.53 | 5.8/2.6 |
| *non-aPT* | 25 | 1,000 | 0.133 | 0.573 | 0.590 | −0.440 | −0.50 | 0/1/29 | $1.7 \times 10^{-6}$ | $6.8 \times 10^{-5}$ | 0.24/0.57 | 5.8/2.3 |
| *non-aPT* | 25 | 2,000 | 0.133 | 0.600 | 0.583 | −0.467 | −0.50 | 0/1/29 | $1.7 \times 10^{-6}$ | $6.8 \times 10^{-5}$ | 0.24/0.56 | 5.8/2.3 |
| *non-aPT* | 50 | 250 | 0.323 | 0.480 | 0.473 | −0.157 | −0.20 | 4/10/16 | 0.014 | 0.267 | 0.25/0.57 | 5.2/3.1 |
| *non-aPT* | 50 | 500 | 0.323 | 0.553 | 0.540 | −0.230 | −0.25 | 1/12/17 | 0.0014 | 0.035 | 0.25/0.57 | 5.2/2.2 |
| *non-aPT* | 50 | 1,000 | 0.323 | 0.667 | 0.650 | −0.343 | −0.30 | 0/9/21 | $4.5 \times 10^{-5}$ | 0.0015 | 0.25/0.61 | 5.2/2.2 |
| *non-aPT* | 50 | 2,000 | 0.323 | 0.600 | 0.600 | −0.277 | −0.30 | 1/13/16 | 0.0011 | 0.029 | 0.25/0.61 | 5.2/1.5 |
| *non-aPT* | 100 | 250 | 0.507 | 0.507 | 0.577 | +0.000 | 0.00 | 6/18/6 | 1.000 | 1.000 | 0.40/0.62 | 4.6/2.5 |
| *non-aPT* | 100 | 500 | 0.507 | 0.487 | 0.613 | +0.020 | 0.00 | 4/22/4 | 0.453 | 1.000 | 0.40/0.63 | 4.6/1.9 |
| *non-aPT* | 100 | 1,000 | 0.507 | 0.523 | 0.640 | −0.017 | 0.00 | 4/19/7 | 1.000 | 1.000 | 0.40/0.65 | 4.6/1.5 |
| *non-aPT* | 100 | 2,000 | 0.507 | 0.600 | 0.600 | −0.093 | 0.00 | 3/16/11 | 0.174 | 1.000 | 0.40/0.62 | 4.6/1.6 |
| *non-aPT* | 250 | 250 | 0.593 | 0.600 | 0.437 | −0.007 | 0.00 | 5/18/7 | 0.761 | 1.000 | 0.59/0.70 | 3.0/2.2 |
| *non-aPT* | 250 | 500 | 0.593 | 0.597 | 0.537 | −0.003 | 0.00 | 5/19/6 | 1.000 | 1.000 | 0.59/0.68 | 3.0/1.9 |
| *non-aPT* | 250 | 1,000 | 0.593 | 0.523 | 0.537 | +0.070 | 0.00 | 8/17/5 | 0.075 | 1.000 | 0.59/0.69 | 3.0/1.6 |
| *non-aPT* | 250 | 2,000 | 0.593 | 0.583 | 0.550 | +0.010 | 0.00 | 4/21/5 | 0.570 | 1.000 | 0.59/0.69 | 3.0/1.5 |
| *non-aPT* | 500 | 250 | 0.800 | 0.730 | 0.410 | +0.070 | 0.00 | 6/23/1 | 0.141 | 1.000 | 0.69/0.78 | 2.3/1.5 |
| *non-aPT* | 500 | 500 | 0.800 | 0.593 | 0.570 | +0.207 | 0.00 | 13/16/1 | 0.0032 | 0.077 | 0.69/0.78 | 2.3/1.5 |
| *non-aPT* | 500 | 1,000 | 0.800 | 0.573 | 0.573 | +0.227 | 0.00 | 14/15/1 | $9.7 \times 10^{-4}$ | 0.026 | 0.69/0.77 | 2.3/1.6 |
| *non-aPT* | 500 | 2,000 | 0.800 | 0.533 | 0.600 | +0.267 | +0.50 | 16/14/0 | $6.3 \times 10^{-5}$ | 0.0021 | 0.69/0.73 | 2.3/1.2 |

TF standard deviations were fitted exclusively on the 40 Estimation Donors per split and applied identically to the 39 disjoint Reference Donors (pre- and post-$L_2$ sensitivity runs used identical 30 donor partitions with independent cell subsampling draws). Split-half aPT reference-vs.-reference target stability across the 30 splits was $J = 1.000$, $\rho = 0.838$, and 1.60 mean sign disagreements. Med. gives paired median $\Delta J$ (zero in 5/8 primary $n_I = 500$ settings due to discrete Jaccard ties); W/T/L denotes focal-only wins/ties/losses across 30 splits; $p_{\text{nom}}$ is two-sided paired Wilcoxon removing zero differences prior to SciPy's automatic method selection (`zero_method='wilcox'`, conditional on repeated partitions of the observed 79-donor atlas; exact midrank sign enumeration yields comparable significance, e.g., shifting non-aPT $(500, 500)$ $p_{\text{Holm}}$ from 0.077 to 0.041); $p_{\text{Holm}}$ adjusts across all 40 $J$ tests; Flips gives mean sign disagreements (focal/pooled). Focal-only beats pooling on mean $J$ in 0/8 ($n_I = 25$), 0/8 (50), 1/8 (100, 1 tie), 3/8 (250), and 8/8 (500) settings (note that in *diff. PT* at $(500, 2{,}000)$, $H$-only itself reaches 0.883 vs. focal-only 0.800), while pooling retains higher mean $\rho$ and fewer sign disagreements in all 40/40 settings.

#### Panel B: Exact Dual-Pipeline Proposition 2 Sign-Flip and Capacity Reconciliation (Primary Pre-$L_2$ vs. Sensitivity Post-$L_2$)

| TF Spec. | Cohort / Stratum | $p$ | $C_{\text{pool}}/C_{\text{loc}}$ | W/U/C/F | Uniq. R1 | Final Flips / Uniquely Rank-1 TFs |
|---|---|---|---|---|---|---|
| Pre-$L_2$ | Mouse GSE139107 | 2.5% | 1.714 | 4/2/1/4 | 1 | *GATA3, RREB1, FOS, EGR1 / FOS* |
| Pre-$L_2$ | Mouse GSE139107 | 10% | 2.208 | 2/3/1/3 | 2 | *GATA3, FOS, EGR1 / FOS, EGR1* |
| Pre-$L_2$ | Mouse GSE139107 | 25% | 2.393 | 1/4/1/3 | 3 | *GATA3, FOS, EGR1 / GATA3, FOS, EGR1* |
| Pre-$L_2$ | Mouse GSE139107 | 50–75% | 2.183 | 0/3/0/3 | 3 | *GATA3, FOS, EGR1 / GATA3, FOS, EGR1* |
| Pre-$L_2$ | KPMP *diff. PT* | 2.5% | 0.781 | 2/0/0/2 | 0 | *ESRRG, FOS* / none |
| Pre-$L_2$ | KPMP *diff. PT* | 10–75% | 1.257 | 1–2/1–2/1–2/0 | 0 | none (rank-1 cancels within-state flips) |
| Pre-$L_2$ | KPMP *non-aPT* | 2.5–75% | 1.221 | 0–1/0–1/0–1/0 | 0 | none (rank-1 cancels at 2.5–10%) |
| Post-$L_2$ | Mouse GSE139107 | 2.5% | 1.819 | 4/1/1/3 | 0 | *GATA3, RREB1, FOS* / none |
| Post-$L_2$ | Mouse GSE139107 | 10% | 2.399 | 3/3/2/2 | 1 | *GATA3, FOS / FOS* |
| Post-$L_2$ | Mouse GSE139107 | 25–75% | 2.386 | 1/3/1/2 | 2 | *GATA3, FOS / GATA3, FOS* |
| Post-$L_2$ | KPMP *diff. PT* | 2.5% | 0.846 | 1/0/0/1 | 0 | *EGR1* / none |
| Post-$L_2$ | KPMP *diff. PT* | 10–75% | 1.294 | 0/1/0/1 | 1 | *FOS / FOS* |
| Post-$L_2$ | KPMP *non-aPT* | 2.5–75% | 1.280 | 1/0/0/1 | 0 | *FOS* / none |

Exact reconciliation under identical state $Z$ ($L_2$-PCA), classifier $w$, and trace-based ridge penalty rule $\lambda(p) = 0.05\,\mathrm{tr}(\Sigma_{XX}(p))/q$ (Eq. 4 Sherman–Morrison identity verified $< 10^{-10}$ on every row). Pre-$L_2$ (Primary) matches Main Figures 2–3 identically ($2.393\times$, $2.183\times$, $1.257\times$, $1.221\times$; Mouse 4/3 flips; KPMP *ESRRG, FOS* at 2.5% and 0 at 10–75%). For multi-fraction rows, $C_{\text{pool}}/C_{\text{loc}}$ displays the $p = 50\%$ ratio. W/U/C/F counts within-state flips ($W$, evaluated via exact $\bar{g}(p)$ retaining mixture-dependent $\lambda(p)$, distinct from the fixed-$\lambda_{\text{ref}}$ ablation), update flips ($U$), cancelled flips ($C$), and final flips ($F = W \oplus U$); Uniq. R1 requires strict within-state agreement ($g_{\text{loc}}\bar{g} > 10^{-12}$) reversed by the rank-1 update.

#### Panel C: Strictly Leakage-Free Out-of-Donor Log-Ratio MSE Decomposition and Oracle Diagnostic (Separate 30-Split KPMP Replication, Primary Pre-$L_2$, 150 Split–Fraction Evaluations)

| Stratum / Test Target | $\text{MSE}_{\text{num}}$ | $\text{MSE}_{\text{den}}$ | $-2\,\mathbb{E}[ab]$ | $\text{MSE}_{\text{tot}}$ | $\frac{D}{N+D}$ | $\frac{D}{\text{Tot}}$ | $R^2_{\text{train den}}$ | $R^2_{\text{oracle den}}$ |
|---|---|---|---|---|---|---|---|---|
| *diff. PT* (Analytical) | 0.00703 | 0.03363 | +0.00514 | 0.04580 | 82.72% | 73.43% | −0.463 | +0.791 |
| *diff. PT* (Emp. 30-split) | 0.00775 | 0.03363 | +0.00538 | 0.04675 | 81.27% | 71.93% | −0.445 | +0.753 |
| *non-aPT* (Analytical) | 0.00779 | 0.03363 | +0.00484 | 0.04626 | 81.19% | 72.69% | −2.518 | +0.419 |
| *non-aPT* (Emp. 30-split) | 0.00922 | 0.03363 | +0.00532 | 0.04816 | 78.49% | 69.82% | −2.723 | +0.291 |

TF standard deviations and training moments fitted exclusively on 39 Training Donors per split and evaluated on 40 disjoint Test Donors in a separate 30-split KPMP replication (5 empirical mixture draws per split and non-anchor fraction; $n = 150$ per row; pre- and post-$L_2$ runs share identical 30 donor partitions with independent cell draws; all 150 raw split rows exported in `auditC_leakfree_log_mse_raw.csv`). Centered denominator variance is 0.03352 vs. squared log-bias 0.00011; numerator–denominator correlations $r = -0.159$ to $-0.200$. The final two columns compare per-split mean raw-scale $R^2$ using the training denominator ($R^2_{\text{train den}}$) versus substituting the unseen test-donor denominator ($R^2_{\text{oracle den}}$, an explicit oracle diagnostic).

### Supplementary Note S1: Controlled $2 \times 2$ Dynamic Optimal Transport Audit, Mahalanobis Proximity, and Grouped Animal-Cohort Evaluation

To examine whether the same mixture-covariance inflation and boundary-versus-proximity distinctions persist when linear TF operators are extended into a two-stage temporal system, we performed a controlled $2 \times 2$ Sinkhorn Optimal Transport (OT) audit (80 iterations, $\varepsilon = 0.15\,\mathrm{median}(C)$) on the exact 799 shared symbols and 18 TFs in murine GSE139107, crossing OT training population (Whole-Tissue Day 2 $\rightarrow$ Day 14 vs. Injured-Only Day 2 $\rightarrow$ Day 14 *NewPT2*) with transcriptomic representation ($z$-scored PCA vs. per-cell $L_2$ PCA; Supplementary Figure S1A). Because individual cells are not longitudinally tracked across animals, these OT couplings represent inferred population-level correspondences rather than observed single-cell lineages. For each coupling, Day 2 states were mapped to barycentric Day 14 targets and fitted with an affine transition $z_{\mathrm{d14}} = A_2 z_{\mathrm{d2}} + b_2$ ($A_2 \in \mathbb{R}^{30 \times 30}$, Ridge $\alpha = 10$). Combining $A_2$ with Day 2 and Day 14 TF-to-state operators ($B_{\mathrm{d2}}, B_{\mathrm{d14}} \in \mathbb{R}^{30 \times 18}$) gives the two-stage controlled system $z_{\mathrm{d14}} = A_2(z_{\mathrm{d2}} + B_{\mathrm{d2}} u_{\mathrm{d2}}) + b_2 + B_{\mathrm{d14}} u_{\mathrm{d14}}$, with early effective gain $g_{\mathrm{early}} = B_{\mathrm{d2}}^\top A_2^\top w$, late gain $g_{\mathrm{late}} = B_{\mathrm{d14}}^\top w$, spectral radius $\rho(A_2)$, and largest singular value $\sigma_{\max}(A_2)$.

The $2 \times 2$ audit showed that both dynamic amplification and bounded linear-boundary crossing depend jointly on training population and representation (Supplementary Figure S1A–B). Under whole-PT $z$-PCA, propagation amplified the Day 2 operator ($\rho(A_2) = 1.720$, $\sigma_{\max}(A_2) = 1.748$, directional amplification 1.380), yet late bounded capacity still exceeded early capacity ($C_{\max} = 19.75$ vs. 18.07; total predicted endpoints $\ell \leq 0$: 93.7% Late vs. 92.8% Early, corresponding among initially positive nuclei $\ell_0 > 0$ to 477/515 [92.6%] vs. 472/515 [91.7%] newly crossing). Refitting on the same whole-PT samples in $L_2$-PCA reduced operator gain below unity ($\rho = 0.550$, $\sigma_{\max} = 0.593$, amplification 0.641), widening the late-over-early gap ($C_{\max} = 9.35$ vs. 4.55; total endpoints $\ell \leq 0$: 100.0% Late vs. 87.8% Early, corresponding among $\ell_0 > 0$ nuclei to 442/442 [100.0%] vs. 369/442 [83.5%] newly crossing). Restricting both OT and local operators ($B_{\mathrm{d2}}, B_{\mathrm{d14}}$) to injured Day 2 $\rightarrow$ Day 14 *NewPT2* nuclei produced contractive dynamics in both $z$-PCA ($\rho = 0.796$, $\sigma_{\max} = 0.816$, amplification 0.549; early 5.82 vs. late 9.38) and $L_2$-PCA ($\rho = 0.279$, $\sigma_{\max} = 0.288$, amplification 0.254; early 1.12 vs. late 2.93), yielding 0/600 (0.0%) newly crossing initially positive nuclei under standardized 6-TF bounds despite monotonic increases in $C_{\max}$ from $(6, 0)$ to $(0, 6)$ (all 18 TFs: $5.82 \rightarrow 9.38$; excluding *CREB5*: $5.25 \rightarrow 9.24$). Sweeping control budgets across all 24 combinations of population, representation, sparsity $k \in \{2, 3, 6\}$, and bound $u_{\max} \in \{1.0, 2.0\}$ SD (noting that doubling $u_{\max}$ scales both capacities identically under Equation 1, yielding 12 distinct capacity orderings) confirmed that late bounded capacity exceeded early capacity in 11/12 distinct orderings (22/24 settings). Notably, late capacity $C_{\max,\mathrm{late}}$ dropped from 19.75 (whole-PT $z$-PCA) to 9.38 (injured-only $z$-PCA) under population restriction of $B_{\mathrm{d14}}$ from pooled Day 14 PT to injured-only Day 14 *NewPT2*, consistent with the mixture-covariance inflation mechanism of Equations 2–4. As a marginal-consistency check (expected under balanced Sinkhorn couplings), injured-only OT matched observed Day 14 *NewPT2* mean logits (18.10 vs. 18.10 in $z$-PCA, $W_1 = 3.13$ logit units; 7.40 vs. 7.40 in $L_2$-PCA, $W_1 = 1.24$ logit units), while barycentric averaging reduced predicted standard deviations by approximately 51% in $z$-PCA (3.61 vs. 7.39) and 69% in $L_2$-PCA (0.70 vs. 2.29).

Inspecting all 30 real eigenvalues of the linearized two-stage controllability Gramian $W_c = A_2 B_{\mathrm{d2}} B_{\mathrm{d2}}^\top A_2^\top + B_{\mathrm{d14}} B_{\mathrm{d14}}^\top$ confirmed a steep low-dimensional bottleneck in both regimes (Shannon effective rank 5.11/30 for whole-tissue $z$-PCA and 8.66/30 for injured-only $z$-PCA). Evaluating the regularized Mahalanobis distance $D_H(z) = \sqrt{(z - \mu_H)^\top (\Sigma_H + 0.1I)^{-1} (z - \mu_H)}$ in 30D $z$-PCA from Day 14 *NewPT2* cells ($n = 600$) to Healthy Control PT before and after optimal bounded 3-TF control under the local Day 14 operator $B_{\mathrm{d14}}$ separated geometric proximity from linear-boundary crossing (Supplementary Figure S1C): mean $D_H(z)$ decreased by 9.2% ($16.80 \rightarrow 15.25$) with 590/600 (98.3%) of cells moving strictly closer by $D_H$, yet under the shared linear operator (uniform shift $\Delta\ell = -4.99$) cells remained far from the healthy distribution and only 13/596 (2.2%) of initially positive nuclei crossed $\ell \leq 0$.

Finally, 3-fold held-out animal-cohort evaluation (holding out one independent Day 2 animal cohort and one independent Day 14 animal cohort per fold, refitting scaling, PCA, and Sinkhorn OT inside training folds; Supplementary Figure S1D) showed that a 2-layer MLP ($W_1 = 3.48 \pm 1.14$; per-fold $3.93, 4.32, 2.19$), Linear Ridge ($4.00 \pm 1.14$; per-fold $3.88, 5.20, 2.93$), and Mean-Shift baseline ($4.04 \pm 1.87$; per-fold $3.46, 6.13, 2.52$) performed comparably within fold-to-fold noise, whereas Identity ($6.83 \pm 2.24$) and RBF Kernel Ridge ($7.83 \pm 1.63$) had higher error; held-out barycenter $R^2$ was negative across all three fitted regression models ($-0.91$ to $-1.43$). Evaluating static TF-to-state regression $B$ conditional on the shared global $L_2$-PCA coordinates yielded positive held-out performance for Linear Ridge in Day 14 *NewPT2* (30D $R^2 = +0.328$, FR-axis $R^2 = +0.144$, $r = +0.398$), Day 2 injured (30D $+0.305$, FR-axis $+0.141$, $r = +0.453$), and pooled All Mouse PT (30D $+0.290$, FR-axis $+0.355$, $r = +0.604$), with within-timepoint pairwise inter-animal cosine similarity of $g = B^\top w$ reaching $0.758 \pm 0.106$ (Day 14 *NewPT2*) and $0.775 \pm 0.038$ (Day 2 injured).

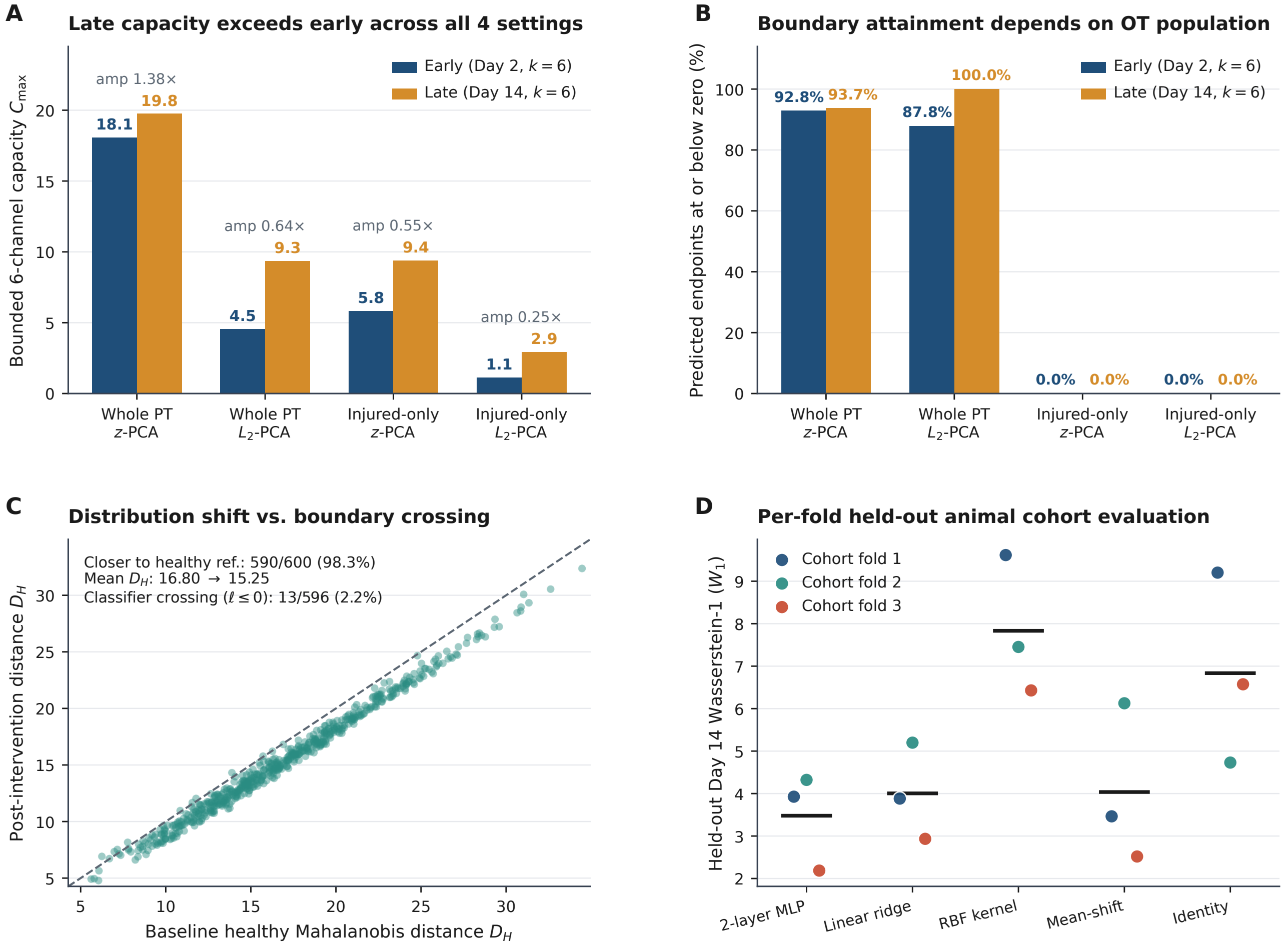


**Supplementary Figure S1: Controlled $2 \times 2$ Dynamic OT Audit, Target Criterion Divergence, and Per-Fold Animal-Cohort Evaluation.** (A) Bounded 6-channel early (Day 2) versus late (Day 14) capacity $C_{\max}$ and directional amplification across Whole-PT vs. Injured-Only populations and $z$-PCA vs. $L_2$-PCA; late capacity exceeds early capacity in 22/24 budget combinations despite $1.38\times$ amplification in Whole-PT $z$-PCA. (B) Fraction of all predicted endpoints at or below zero ($\ell \leq 0$) under standardized 6-TF bounds (bar labels: 92.8% Early vs. 93.7% Late in Whole-PT $z$-PCA, 87.8% vs. 100.0% in Whole-PT $L_2$-PCA, and 0.0% in both Injured-Only regimes; restricting the denominator to initially positive $\ell_0 > 0$ nuclei yields 472/515 [91.7%] vs. 477/515 [92.6%], 369/442 [83.5%] vs. 442/442 [100.0%], and 0/600 [0.0%] newly crossing, respectively). (C) Regularized Mahalanobis distance $D_H(z)$ before (16.80) and after bounded 3-TF control (15.25) in 30D $z$-PCA under local $B_{\mathrm{d14}}$: 590/600 (98.3%) of evaluated nuclei move closer to the healthy reference distribution, whereas only 13/596 (2.2%) of initially positive nuclei cross $\ell \leq 0$ ($\Delta\ell = -4.99$). (D) Per-fold held-out Day 14 Wasserstein-1 distance ($W_1$) across three grouped splits with overlapping training samples (explicit time-specific grouping; horizontal bars: mean; terminal sampling at Day 2 and Day 14).
